# Will This Particle Be Engulfed? Predicting the Mechanics of Phagocytosis

**DOI:** 10.64898/2026.12.04.771366

**Authors:** Peyman Shadmani, Alaina Cockerell, Behzad Mehrafrooz, Jim Lees, Krasimira Tsaneva-Atanasova, David M. Richards

## Abstract

Phagocytosis is central to immune defence and the cellular uptake of engineered particles, yet the physical mechanisms controlling engulfment speed and success remain poorly understood. Here, we combine live-cell imaging with a predictive vertex model to investigate how particle size, cell mechanics and actin regulation govern phagocytosis. We measure mouse macrophages engulfing opsonised polystyrene beads of radius 6.3–10.7 *µm* and compare their dynamics with published measurements of human neutrophils engulfing smaller beads of radius 1.8–3.1 *µm*. Despite this approximately sixfold range in particle radius, engulfment rate and particle pull-in speed vary relatively little, while pseudopod width increases before saturating at larger radii. Total engulfment time nevertheless increases with particle size. To explain these observations, we develop a vertex model coupling cortical mechanics, membrane deformation, receptor–ligand binding and reaction–diffusion-mediated actin recruitment. After fitting the model to neutrophil measurements, we reproduce macrophage engulfment dynamics by changing only cortical tension. Without fitting to total engulfment time, particle push-out or cup-base-angle dynamics, the model captures additional features of engulfment and identifies critical thresholds in actin influx, actin force and activator lifetime below which engulfment fails. Changes in inhibitor kinetics also reproduce experimentally observed transient particle push-out. Together, these findings establish a mechanistic framework for predicting phagocytic dynamics and engulfment success, with potential applications in understanding and controlling the immune uptake of engineered particles.

## Introduction

Phagocytes can engulf a remarkable range of targets, from micrometre-sized bacteria to much larger apoptotic cells. This process, termed phagocytosis, is carried out most prominently by professional phagocytes such as neutrophils and macrophages, although many other cell types can also engulf large particles. Phagocytosis is an important part of innate immunity against bacteria, fungi and other pathogens. This process also removes apoptotic cells and debris, and helps determine whether particulate drug carriers are taken up by the immune system. ^1^ A single phagocyte may therefore encounter targets ranging from a *∼*1 *µ*m bacterium to a *∼*10 *µ*m apoptotic cell or opsonised bead. It is not clear whether the same mechanics can account for engulfment across this range. In particular, we do not know how target size affects cup speed, force balance and cup geometry.

Much of what we know about the mechanics of phagocytosis comes from two types of experiment. Micropipette measurements of human neutrophils engulfing antibody-opsonised beads showed that cortical tension rises during engulfment and resists growth of the cup.^2,3^ Thus, both mechanical forces and biochemical signalling play crucial roles in regulating phagocytosis. Imaging of macrophages and other adherent phagocytes on IgG-coated targets has also shown that cup growth can stall for a period that depends on target size.^4^ Target geometry is important as well, and can determine whether engulfment starts and whether it reaches completion.^1^

A number of mathematical models have been used to understand these observations. Energy-based and finite-element approaches reproduce aspects of the size and shape dependence of engulfment.^3,5–7^ Curvature-coupled active-matter models have also shown how actin-nucleating proteins can organise at the edge of a growing cup. ^8^ More recently, deformable microparticle sensors have made it possible to measure the forces exerted during engulfment directly,^9^ and a theoretical study of macrophages and neutrophils has explained cell-dependent particle-shape preferences in terms of cell mechanics, linking these predictions to the design of engineered drug carriers.^10^ That work emphasises which shapes are preferred and the energetic requirements for engulfment. However, these mechanisms have yet to be integrated into a model that resolves engulfment in time, is calibrated against one phagocyte type and validated against another, and derives actin-generated forces from a spatially varying regulatory system rather than prescribing them *a priori*. Such a model can also predict the thresholds that separate successful from failed engulfment.

Here, we combine quantitative experiments with a mechanistic vertex model to uncover how cell mechanics and actin regulation govern the dynamics and success of phagocytosis. We first employ live-cell imaging of mouse RAW 264.7 macrophages engulfing opsonised polystyrene beads of radius 6.3-10.7 *µ*m delivered to the cell surface by micropipette (Fig. 1). These experiments allow us to measure cup growth, bead pull-in and push-out, cup thickness, cup base angle, and changes in cell size and shape. We then compare these results with the human neutrophil measurements of Herant, Heinrich and Dembo for beads of radius 1.8-3.1 *µ*m.^2,3^ Next, we develop a two-dimensional vertex model of the phagocyte and target boundaries. The model includes cortical tension, membrane curvature, cytosolic volume conservation and receptor-ligand binding, together with an activator-inhibitor reaction-diffusion system that drives pseudopod growth (Fig. 2). The vertex description follows our previous approach, ^11^ with new binding and actin terms for phagocytosis. We fit the mechanical and biochemical parameters to the neutrophil data and use the fitted model to ask how each parameter affects engulfment and when engulfment fails. We further identify the mechanisms driving particle push-out and establish how these can lead to stalled or failed engulfment. Finally, we test whether the model can predict macrophage engulfment dynamics with minimal changes to the parameters calibrated against neutrophils. We find that changing cortical tension alone, from *C_t_* = 0.039 to 0.065 and with all other parameters held at their neutrophil values, reduces the root-mean-square relative error on the five fitted summary statistics from 25% to 15% (R = 6.3 and 10.7 µm pooled). This suggests that the core actin-signalling machinery can remain similar between professional phagocyte types,^12^ while their mechanics differ.

**Figure 1:**
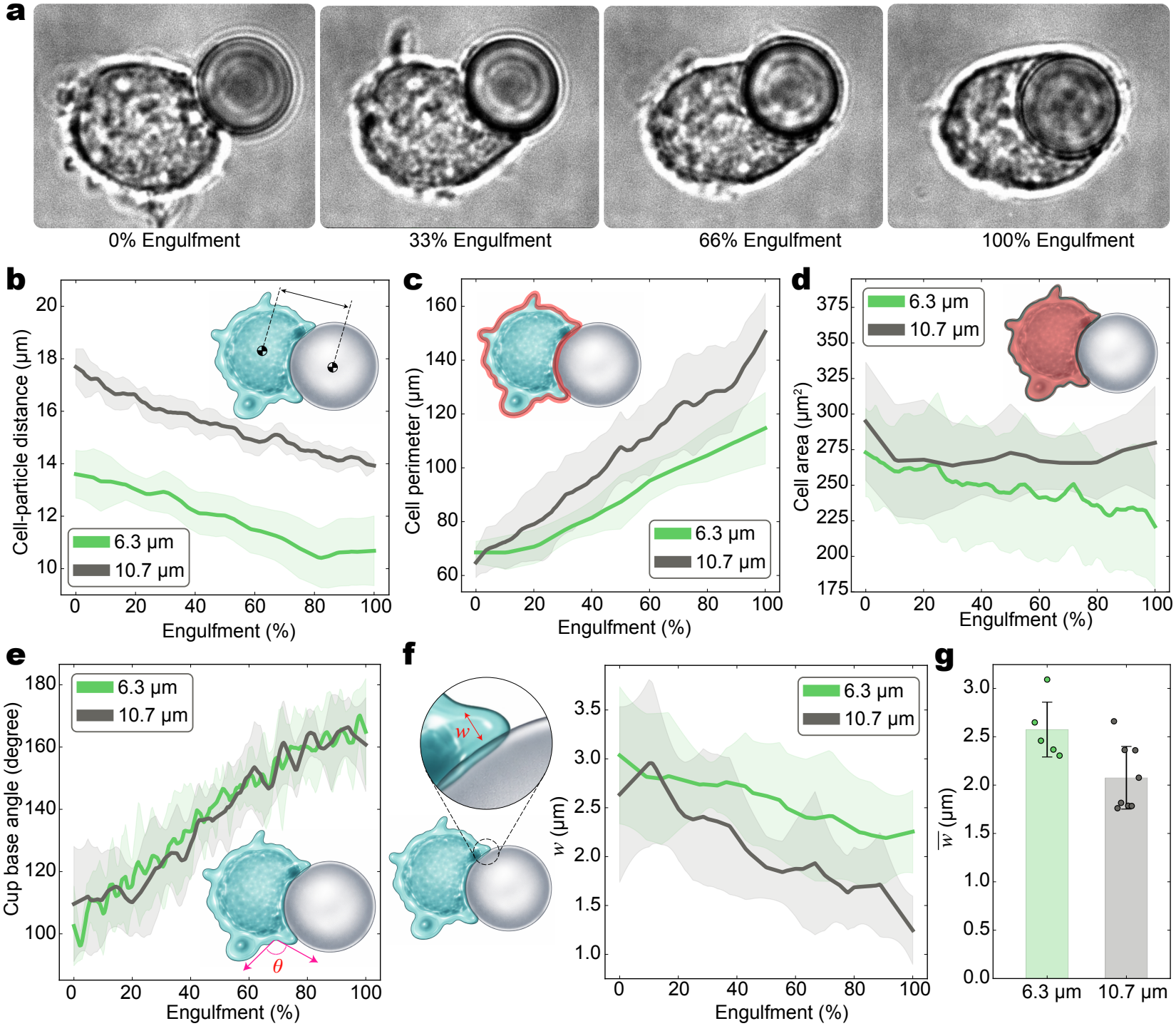
Phagocytic engulfment of a polystyrene particle by a macrophage. **a,** Time-lapse images of a macrophage engulfing a spherical polystyrene particle of diameter 12.6 *µ*m, from initial contact (0%) to complete engulfment (100%). **b-f,** Quantitative measurements during engulfment. **b,** Cell-particle distance. **c,** Projected cell perimeter. **d,** Projected cell area. **e,** Cup base angle, measured between the main cell body and the extending pseudopod. **f,** Cup width *w*, defined as the average pseudopod thickness around the phagocytic cup in each frame. Solid lines show the mean and shaded regions show the standard error across replicates. Data were obtained from 8 independent events for 10.7 *µ*m particles and 6 events for 6.3 *µ*m particles. **g,** Time-averaged cup width across the engulfment event, averaged over all replicates. Error bars show the standard deviation.

**Figure 2:**
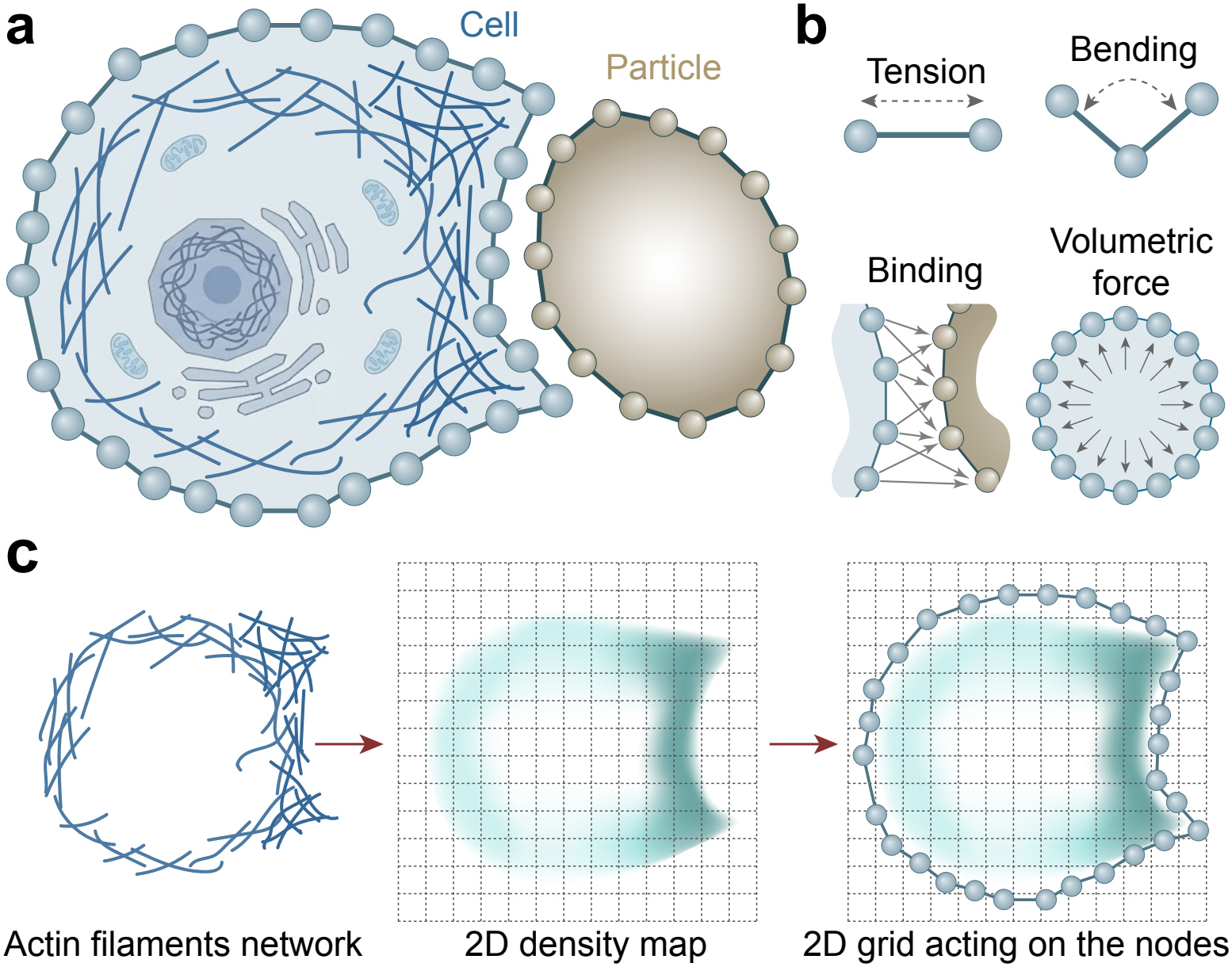
Vertex model of phagocytosis. **a,** The phagocyte (blue) and particle (brown) are represented as closed polygons made from vertices connected by edges. The actin network is shown schematically inside the cell. **b,** Mechanical forces acting on each vertex: (*i* ) cortical tension between adjacent vertices, (*ii* ) bending resistance, (*iii* ) receptor-ligand binding between nearby cell and particle vertices, and (*iv* ) the volume force that represents cytosolic incompressibility. **c,** The actin network is coarse-grained into a two-dimensional activator-inhibitor field on a regular lattice. The resulting spatially varying actin force is applied to the membrane vertices and drives shape change.

### Experiments

We first measured phagocytosis in mouse RAW 264.7 macrophages using opsonised polystyrene beads of radius *R* = 6.3 and 10.7 *µ*m. The beads were placed directly onto the cell surface with a glass capillary micropipette and imaged by bright-field microscopy at 37 *^◦^*C. Successful engulfment was confirmed using the pH-sensitive label pHrodo Red. For each event we measured the cup size *a*(*t*), cell-bead centre-to-centre distance *d*(*t*), local pseudopod thickness *w*(*s, t*), cup base angle *θ*(*t*), projected cell circumference and projected cell area (Materials and Methods). The last two quantities are proxies for cell surface area and volume in the finite-prism approximation used below.^13^ Figure 1 shows a representative event for a bead of diameter 12.6 *±* 1.0 *µ*m, corresponding to *R ≈* 6.3 *µ*m. The pseudopod is thickest near the base of the cup and becomes thinner towards the tip (Fig. 1f). The cup base angle also increases during engulfment, from close to 90*^◦^* at first contact towards 180*^◦^* at completion (Fig. 1e).

### Engulfment rate, pull-in speed, cup thickness and total time across bead radii

For the two main macrophage bead radii, *R* = 6.3 and 10.7 *µ*m, we calculated the engulfment rate *ȧ*, pull-in speed *ḋ* and time-and-cup-averaged pseudopod width *w̿* (Supplementary Fig. S11a-d). We obtained the first two from linear fits to *a*(*t*) and *d*(*t*), and calculated *w̿* by averaging *w̄*(*t*) over time. Each quantity was measured for individual events before averaging across events. We then compared these results with the equivalent measurements from Herant et al. for human neutrophils engulfing beads of radius 1.8-3.1 *µ*m ^2,3^ (Supplementary Fig. S11e-h). This lets us ask whether the same size dependence is seen in two different professional phagocytes.

We find that the engulfment rate *ȧ* changes relatively little across the full six-fold range of bead radii, remaining between 0.12 and 0.23 *µ*m s*^−^*^1^ (Supplementary Fig. S11e). Neither dataset exhibits a pronounced dependence on *R*. Macrophages are slower than neutrophils, with a mean rate of 0.14 *µ*m s*^−^*^1^ compared with 0.19 *µ*m s*^−^*^1^ for neutrophils. Pull-in speed also changes little with radius and is similar for the two cell types (Supplementary Fig. S11f). The situation is different for pseudopod width and total engulfment time. Pseudopod width generally increases with bead radius before levelling off, with a small decrease at the largest macrophage radius (Supplementary Fig. S11g). Total engulfment time increases throughout the range, from approximately 40-70 s for the neutrophil radii to 180-360 s for the macrophage radii (Supplementary Fig. S11h). This is consistent with the cup advancing around the particle at a roughly size-independent speed, while the distance it must travel increases with particle radius *R*.

### Push-out

We also observe a small transient *push-out* immediately after first contact. Before the bead starts to move towards the cell, it first moves a short distance *d*_max_ away and then reverses direction. The displacement increases with bead radius. We find *d*_max_ *≈* 0.10 *µ*m for *R* = 1.8-3.1 *µ*m, *d*_max_ *≈* 0.15 *µ*m for *R* = 6.3 *µ*m and *d*_max_ *≈* 0.21 *µ*m for *R* = 10.7 *µ*m. These values are much smaller than the large, sustained push-out reported for non-opsonised targets such as zymosan. We come back to this difference in the Discussion.

### Model development

To uncover the physical mechanisms governing the observed engulfment dynamics, we developed a two-dimensional vertex model of phagocytic engulfment. The model builds on our previous vertex model of pre-implantation embryo mechanics,^11^ but adds receptor binding and an actin-driven protrusive force. We describe the main ingredients here. Full derivations and details of the finite-prism approximation are given in the Supplementary Information and Materials and Methods.

We represent both the phagocyte and the target by a closed chain of vertices connected by straight edges (Fig. 2a). As in our previous model, the two-dimensional boundary is given an out-of-plane thickness *h*_cell_ fixed by the cell diameter. Four passive mechanical forces act on each cell vertex (Fig. 2b). Cortical tension acts tangentially along the membrane and is proportional to the fractional change in total perimeter, *F*_t_ = *C*_t_(*L − L*_0_)*/L*_0_ *h*_cell_. Membrane bending gives a curvature force directed towards the local centre of curvature. We calculate this as the negative gradient of a discrete bending energy, *F*_c_ = *−C*_c_*h*_cell_(*∂E_A_/∂y*_0_ + 2 *∂E_B_/∂y*_0_), using the local vertex geometry.^14^ Conservation of cytosolic volume gives *F*_v_ = *C*_v_(*V − V*_0_)*/V*_0_ *h*_cell_Δ*L*. Finally, a receptor-ligand binding force, *F*_b_ = *C*_b_Δ*sh*_cell_Δ*L*, acts when a cell vertex comes within a short capture radius of a target vertex. We take binding to be effectively irreversible once it forms. Full details of the curvature force are given in the Supplementary Information. At these length scales inertia is negligible, so the vertices move in the overdamped regime. The net force is balanced by an effective viscous force, *F*_eff_ = *αh*_cell_Δ*Lv*. We also include a stochastic term for thermal membrane fluctuations.

We do not prescribe the actin force in advance. Instead, it is generated by a local activator-inhibitor reaction-diffusion system, motivated by classical pattern-formation models^15^ and descriptions of the actin cortex as an excitable medium. ^16^ We solve the equations on a fixed lattice beneath the moving cell boundary (Fig. 2c):

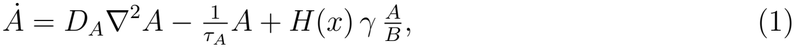

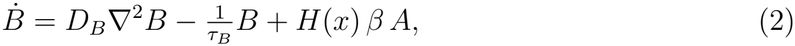

Here *A* is an effective activator that represents the Arp2/3- and Rho-GTPase-driven machinery promoting actin nucleation. The inhibitor *B* represents GAP- and phosphatase-mediated deactivation together with filament disassembly. The function *H*(*x*) restricts production of both species to the membrane that is bound to the target. We allow both species to act locally, rather than using the local-activation/global-inhibition structure of classical models. This is motivated by the short diffusive range of the relevant signalling lipids and GTPases in the plasma membrane. The local difference between activator and inhibitor gives the protrusive force

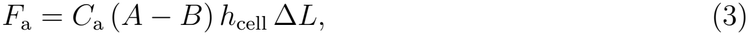

Thus the pseudopod advances where activator exceeds inhibitor and retracts where inhibitor dominates. The same reaction-diffusion system also produces the transient bead push-out seen in the experiments. No separate push-out force is required. We derive this in the subsection “Push-out and its parametric origin” of Model results.

Our model has twelve parameters: the actin force constant *C*_a_, effective viscosity *C*_d_, binding constant *C*_b_, activator and inhibitor diffusion constants *D_A_* and *D_B_*, lifetimes *τ_A_* and *τ_B_*, production rates *γ* and *β*, cortical tension *C*_t_, bending rigidity *C*_c_ and volume constant *C*_v_. We estimate them separately for each phagocyte type by fitting six time-resolved summary statistics of engulfment to the quantified imaging data (Materials and Methods, “Parameter estimation”), so that mechanical and biochemical parameters are free to differ between neutrophils and macrophages. We compare the resulting parameter sets in the Model results section.

For parameter estimation and all subsequent analyses, unless stated otherwise, we assume that the target as rigid. Its vertices can translate together, but their own tension, curvature and volume forces do not change the target shape. Real phagocytic targets are not always rigid, so we also consider a deformable target. A circle already has the smallest possible perimeter for a given enclosed area. If both area and perimeter are fixed, there is therefore no spare boundary length available for buckling, regardless of how small the bending rigidity becomes.^17–19^ For the deformable-target simulations we keep the enclosed area fixed but allow a small amount of extra perimeter. The target can then buckle locally when compressed by the advancing cup. The bending rigidity controls how this deformation is distributed. We use this extension only in the Deformable targets subsection. All other results use the rigid target employed during fitting.

### Model results

We first estimate the model from the neutrophil data, then test whether the resulting model can reproduce macrophage engulfment dynamics with minimal parameter changes. The neutrophil model comes from a full twelve-parameter estimation using a reduced five-term loss. We exclude *θ̇* for the reasons given in the Supplementary Information. To test whether a common mechanistic framework can describe engulfment across different phagocyte types, we retain the eleven parameters estimated from neutrophil data and vary only the cortical tension *C*_t_) to describe macrophages. This approach is motivated by the hypothesis that the core actin-signalling machinery is conserved across professional phagocytes, while their mechanical properties may differ.^12^ As shown below, adjusting cortical tension alone reproduces the macrophage data with an accuracy comparable to that achieved for neutrophils using the fully optimised model, without requiring re-estimation of the remaining parameters. An initial attempt to describe both cell types using a single parameter set was unsuccessful. In particular, reproducing their different engulfment rates required different values of the actin force constant (Supplementary Information). We therefore use the fitted neutrophil model to study the mechanical, target and reaction-diffusion parameters in turn, before returning to macrophages.

### Neutrophil fit quality

Figure 3 compares the fitted neutrophil model with the experimental data at *R* = 2.3 *µ*m. Cup size, cell-bead distance and cell area are all reproduced closely. The cup-averaged pseudopod width and *dw/ds* show larger differences, as expected from their larger contributions to the final loss (Supplementary Information). Part of the discrepancy in *θ* and *w̄* arises from differences between how these quantities are measured in the simulations and experiments. Early in engulfment only a few vertices are bound, so the cup shoulders and the bound region are poorly defined. The automatic estimates of cup base angle and pseudopod width are therefore least reliable at this stage. This matters less for the summary statistics used in the parameter estimation process because they average over the longer, well-defined part of the event. The raw curves in Fig. 3c,d still show this early discrepancy. Optimisation convergence and the sensitivity around the estimated minimum are given in the Supplementary Information.

**Figure 3:**
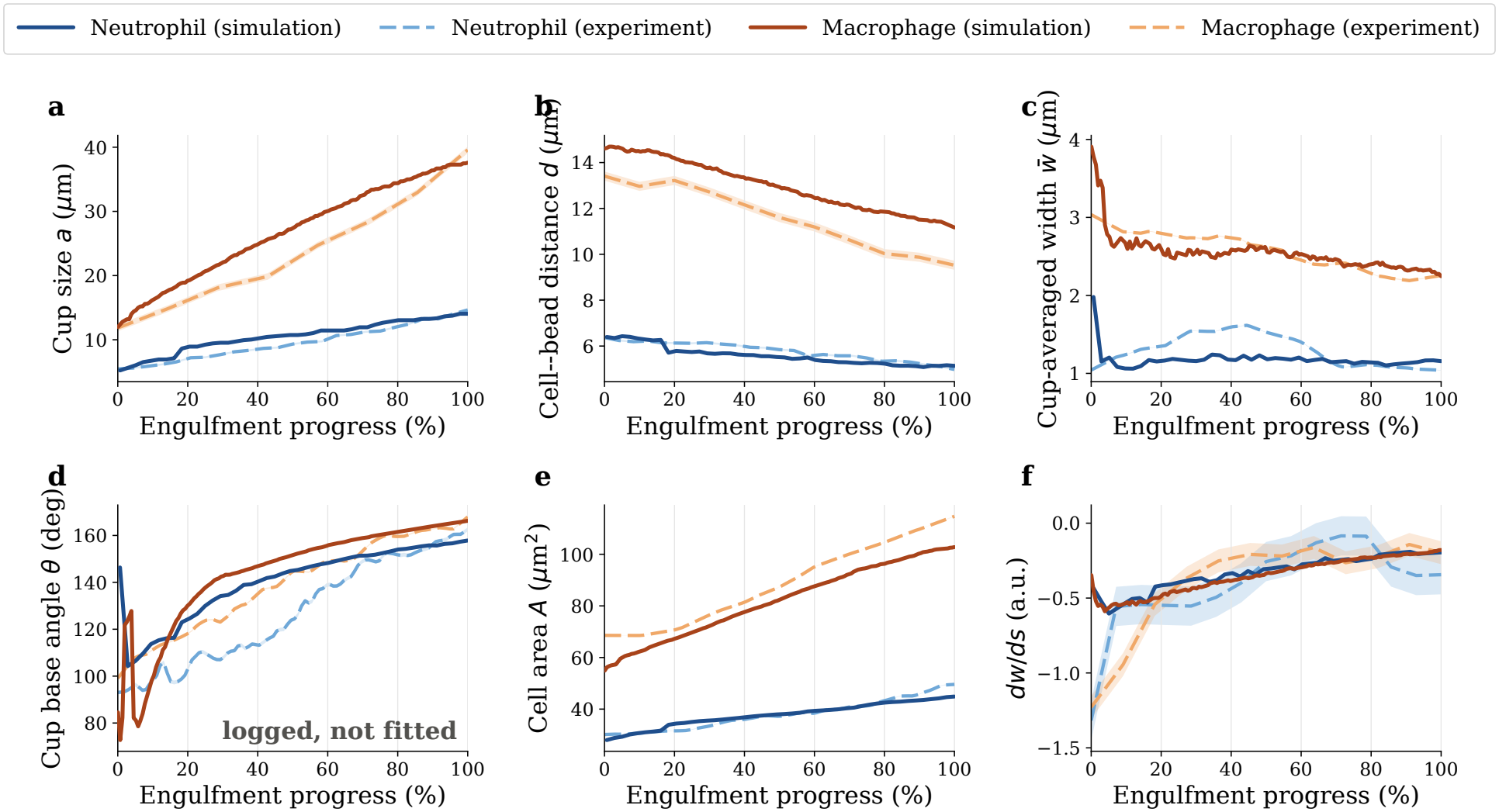
Comparison between simulated and experimental engulfment dynamics. Solid lines show simulations and dashed curves show experiments. The shaded band gives an estimate of within-trace measurement noise (Materials and Methods). Blue curves show the converged twelve-parameter neutrophil fit at *R* = 2.3 *µ*m, the fitted radius with the lowest average relative error across the five fitted quantities. Orange curves show the macrophage result at *R* = 6.3 *µ*m, using *R*_cell_ = 8.1 *µ*m and *C*_t_ = 0.065, with all other parameters fixed at their neutrophil values. The macrophage value of *C*_t_ was fitted jointly to *R* = 6.3 and 10.7 *µ*m. Time is shown as percentage completion so that the *∼* 40 s neutrophil event and *∼* 160 s macrophage event can be compared on the same axis. Absolute rates and durations are shown in Supplementary Fig. S12. The shaded region is the standard deviation of each experimental trace around its smoothed trend and does not represent biological replicate variability. **a,** Cup size *a*. **b,** Cell-bead distance *d*. **c,** Cup-averaged pseudopod width *w̄*. **d,** Cup base angle *θ*, which is simulated but excluded from the fitted loss. **e,** Cell area *A*. **f,** *dw/ds*. For neutrophils, the agreement is closest for *a*, *d* and *A*, while *w̄* and *dw/ds* show larger residual differences. The macrophage result shows a similar pattern at its larger radius and longer timescale.

### Macrophage fit via a single mechanical parameter

We next ask whether the slower macrophage engulfment can be explained by changing cortical tension alone. We start from the converged neutrophil parameter set and change the cell radius to the measured macrophage value, *R*_cell_ = 8.1 *µ*m. The other eleven parameters are left unchanged. We then vary *C*_t_ and calculate the same five-term loss used for the neutrophil fit, now pooled across *R* = 6.3 and 10.7 *µ*m.

The pooled loss has a broad minimum for *C*_t_ *≈* 0.065-0.08, with a value of about 14.5 across this range (Supplementary Fig. S11). This is around 1.7-2 times the neutrophil value of 0.0386. Keeping the neutrophil tension unchanged gives a much larger pooled loss of 24.8. We use *C*_t_ = 0.065 as the representative macrophage value. If we fit only the *R* = 6.3 *µ*m data, the preferred value is instead *C*_t_ = 0.06. However, this gives a noticeably worse result at *R* = 10.7 *µ*m. We therefore proceed by fitting the two macrophage radii together.

Figure 3 shows the resulting *R* = 6.3 *µ*m trajectory in orange. Cup size, cell-bead distance and cell area follow the experimental data reasonably closely over the full *∼* 156 s event. As for the neutrophil fit, cup-averaged width and *dw/ds* show the larger residual differences. At *R* = 10.7 *µ*m, the same value *C*_t_ = 0.065 gives a per-radius loss of 16.6, which is comparable with the residual error of the neutrophil fit. At this radius, the simulation reaches complete engulfment, although the cup-base-angle measurement is affected by the near-frustrated geometry described in Materials and Methods.

The choice of cortical tension was motivated by its clear biological interpretation as a cell-type-specific difference, rather than by an exhaustive optimisation of all twelve model parameters to achieve the best fit to the macrophage measurements. The result is consistent with the idea that the core actin-signalling machinery need not be refitted independently for neutrophils and macrophages,^12^ while an important difference between the two cell types is mechanical.

### Cell mechanical characteristics

We begin by varying the mechanical properties of the cell (Fig. 4). Cell radius has a strong effect on engulfment. For a fixed target size, larger cells engulf more quickly and smaller cells are much slower (Fig. 4a,c). This is because a target that is large relative to the cell causes a greater increase in cortical tension, leaving less force available for pseudopod growth. Varying cell and target radius together gives the same result (Fig. 4b). Engulfment time increases with target radius at every cell size and decreases as the cell becomes larger. Once the target approaches or exceeds the size of the cell, engulfment becomes very slow and can fail completely. This is consistent with frustrated phagocytosis of oversized targets^20^ and with reports that macrophages can engulf opsonised targets up to approximately their own size.^20^

**Figure 4:**
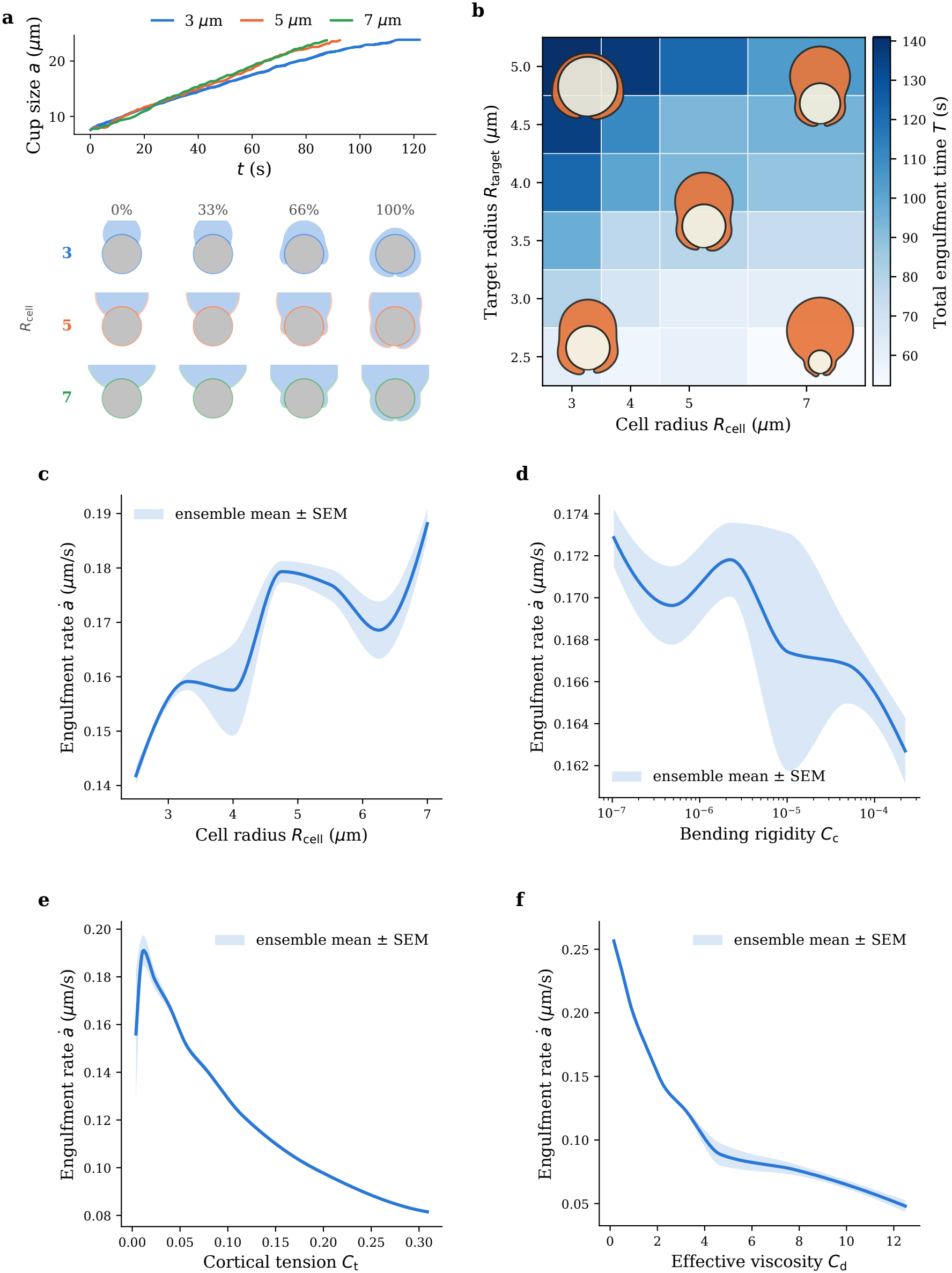
Effect of cell mechanical properties on engulfment. **a,** Cup size *a*(*t*) for *R*_cell_ = 3, 5 and 7 *µ*m. **b,** Total engulfment time *T* as a function of cell and target radius. **c-f,** Engulfment rate *ȧ* as a function of cell radius, bending rigidity *C*_c_, cortical tension *C*_t_ and viscosity *C*_d_, respectively. Panels show *N* = 20 noise ensembles as mean *±* s.e.m.

We next vary the membrane bending rigidity *C*_c_ and cortical tension *C*_t_. Increasing *C*_c_ slows cup growth over roughly two orders of magnitude and eventually prevents engulfment (Fig. 4d; Supplementary Fig. S2-S3). Thus the curvature force resists the advancing cup. Cortical tension behaves differently. At the lowest values tested, increasing *C*_t_ initially makes engulfment faster, before the rate reaches a small maximum and then falls over the rest of the range (Fig. 4e). At sufficiently high tension engulfment stops completely. This suggests that a small amount of tension may help keep the membrane taut against the target, while larger tension resists cup growth. Beyond the initial maximum, cells with larger cortical tension should therefore engulf the same target more slowly. Increasing either bending rigidity or tension also prolongs engulfment and generally produces thicker pseudopods once cup growth slows (Supplementary Fig. S2-S3).

Increasing the effective viscosity *C*_d_ slows both engulfment and bead pull-in (Fig. 4f). The pseudopod width is non-monotonic, with the thinnest cups at intermediate viscosity and thicker cups at either extreme (Supplementary Fig. S3). We use *C*_d_ as an effective measure of the drag from the membrane and cytoskeleton. Thus lower values describe faster, more motile cells and higher values describe slower motion. The volume constant *C*_v_ has a much smaller effect. The engulfment rate falls by about 13% to a shallow minimum and then recovers at the highest values tested, while pseudopod width changes only slightly (Supplementary Fig. S1-S3). In this model, the main role of *C*_v_ is therefore to prevent unrealistic changes in cell volume rather than to set the engulfment speed.

### Actin kinetics

We next vary the reaction-diffusion parameters (Fig. 5; Supplementary Fig. S1-S3). Their effects are much more nonlinear than those of the passive mechanical parameters. Increasing the activator production rate *γ* makes engulfment faster (Fig. 5b). However, below a threshold value the initial push-out is lost, pseudopod formation is delayed and engulfment never begins properly. The pseudopod also becomes wider as *γ* increases because more activator is available to drive growth. Increasing the inhibitor production rate *β* has the opposite effect (Fig. 5c). Engulfment becomes slower, the pseudopod becomes thinner and the push-out is smaller. Above a threshold value of *β*, engulfment fails completely.

**Figure 5:**
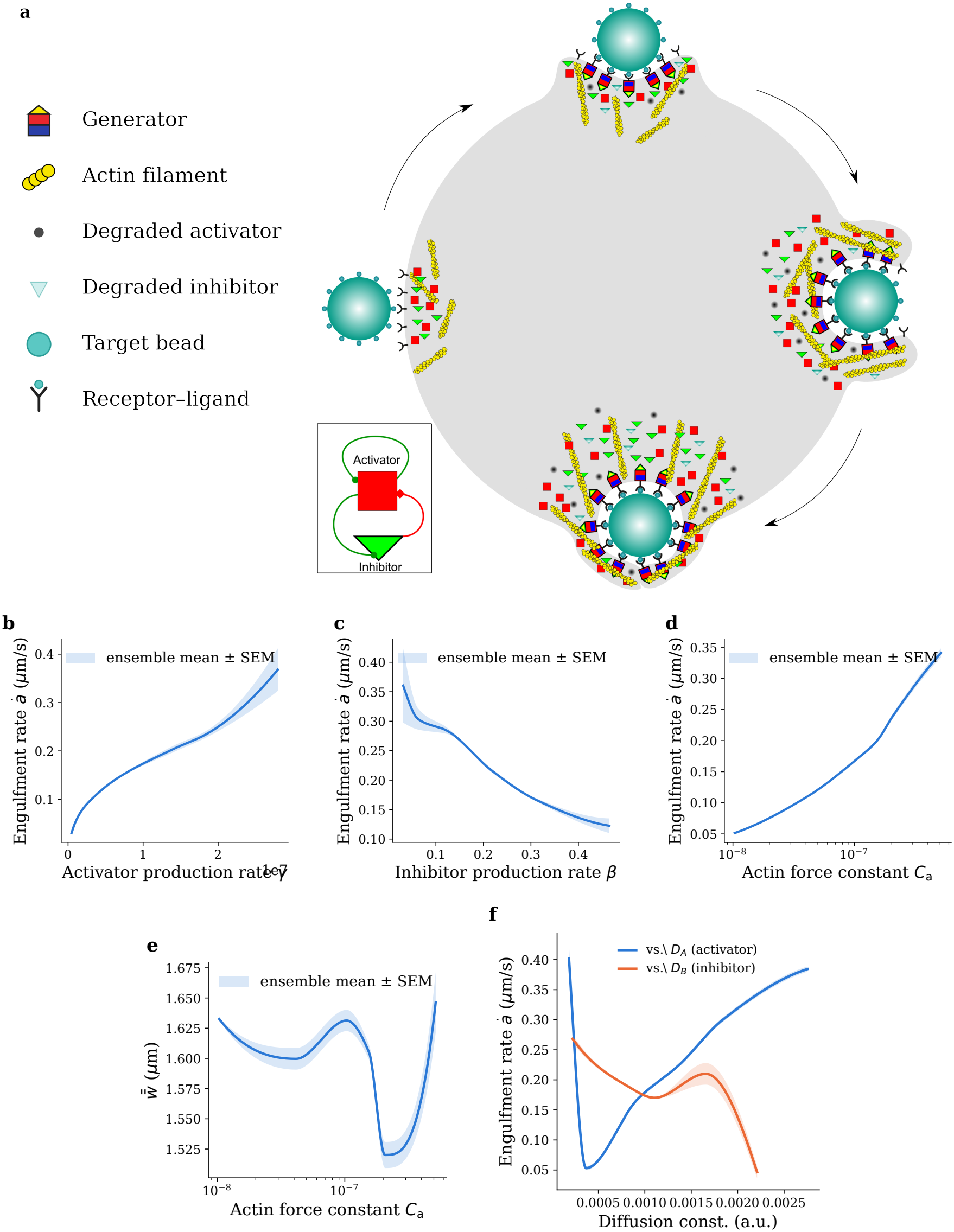
Effect of actin reaction-diffusion parameters on engulfment. **a,** Schematic of the activator-inhibitor mechanism driving pseudopod extension, adapted from.^13^ The inset shows the feedback loop in Eqs. 1-2. **b-d,** Engulfment rate *ȧ* as a function of activator production *γ*, inhibitor production *β* and actin force constant *C*_a_. **e,** Time-and-cup-averaged pseudopod width *w̅̅* as a function of *C*_a_. **f,** Engulfment rate as a function of the diffusion constants *D_A_* and *D_B_*. Panels show *N* = 20 noise ensembles.

The actin force constant *C*_a_ gives two distinct regimes (Fig. 5d). Below a threshold, the cell does not form a clear pseudopod and instead spreads passively over the target, so engulfment fails. Just above this threshold, the engulfment rate rises sharply with *C*_a_. At larger values the increase becomes much weaker because the actin force already dominates the force balance. The pseudopod width is also non-monotonic (Fig. 5e). It first decreases because a faster cup has less time for lateral actin accumulation. At still larger *C*_a_, the stronger actin force pushes the membrane out over a wider region and the pseudopod becomes thicker again.

The diffusion constants *D_A_* and *D_B_* also have non-monotonic effects on the engulfment rate (Fig. 5f). Increasing *D_A_* first decreases the rate and then increases it again, producing a pronounced U-shaped curve. Increasing *D_B_* gives a smaller initial decrease, followed by a local maximum and then a sharp fall at the largest value tested. When diffusion is very small, each species remains close to where it is produced. When diffusion is very large, it spreads over a region larger than the cup. The result therefore depends on the balance between local activation and inhibition. To explain this fully we would need to follow the spatial activator-inhibitor front rather than use a well-mixed picture. Finally, the lifetimes *τ_A_* and *τ_B_* show threshold behaviour similar to the production rates. Engulfment fails for *τ_A_* ≲ 3 s and for *τ_B_* ≳ 20 s, with the rate increasing with *τ_A_* and decreasing with *τ_B_* between these limits (Supplementary Fig. S1). The passive mechanical parameters therefore mainly change the rate of an established cup, whereas the actin kinetics decide whether a cup can start and continue to grow.

#### Pharmacological interpretation

The reaction-diffusion parameters can also be related to drugs that perturb actin. Latrunculin B sequesters G-actin monomers^21^ and cytochalasins cap the fast-growing ends of F-actin.^22^ In our coarse-grained model, both are most naturally represented by a decrease in the activator production rate *γ*. We therefore predict slower engulfment and, for a sufficiently large decrease, complete failure. Jasplakinolide stabilises actin filaments and promotes polymerisation.^23^ This corresponds to increasing *γ* or weakening the inhibitor arm, and predicts faster engulfment with thicker pseudopods. Blebbistatin inhibits myosin II motor activity,^24^ which maps most directly onto a reduction in *C*_a_. The model then predicts a sharp transition to failed engulfment rather than only a gradual slowing.

CK-666 inhibits Arp2/3,^25^ while pentabromopseudilin inhibits myosin motor activity.^26^ In the model these perturbations strengthen the inhibitor arm through *β* and, for pentabromopseudilin, *τ_B_*. Proteasome inhibitors such as lactacystin and MG132 alter regulatory-protein degradation^27^ and can instead be represented by changes in *τ_A_* and *τ_B_*. The predicted effects are summarised in the Supplementary Information. These experiments would provide an independent test of the reaction-diffusion model.

### Force balance and cup geometry

We also compare the forces at the tip of the advancing pseudopod. The actin force *F*_a_ is more than an order of magnitude larger than the curvature, tension and volume forces throughout engulfment. Thus the passive forces mainly resist and shape the cup, while actin drives its advance. This also explains why cup geometry is not set simply by the speed of engulfment. The local shape, including the cup base angle *θ*, depends on the balance between the activator-inhibitor front and the passive forces at a given stage of wrapping. In fact, *θ*(*t*) follows percentage engulfed more closely than absolute time (Supplementary Information). A more comprehensive analysis of the spatial activator–inhibitor front and cup geometry is deferred to future work.

### Target size, shape and orientation

We next vary the target radius while keeping the cell size fixed. Cup size grows approximately linearly with time for every radius tested (Fig. 6a). For small targets, below about *R* = 2.5 *µ*m, the engulfment rate decreases sharply. It then recovers to a broad plateau over approximately *R* = 3-13 *µ*m (Fig. 6b). This plateau agrees with the weak size dependence of *ȧ* in the two experimental datasets once the small-target regime is excluded. The slower engulfment of very small targets may be due to the larger curvature that the membrane must wrap. The total engulfment time behaves differently. It increases with radius throughout the range studied and shows no intermediate optimum (Fig. 6c). Larger targets also move further towards the cell during engulfment (Supplementary Fig. S4d), whereas smaller targets are captured mainly by deformation of the cell itself.

**Figure 6:**
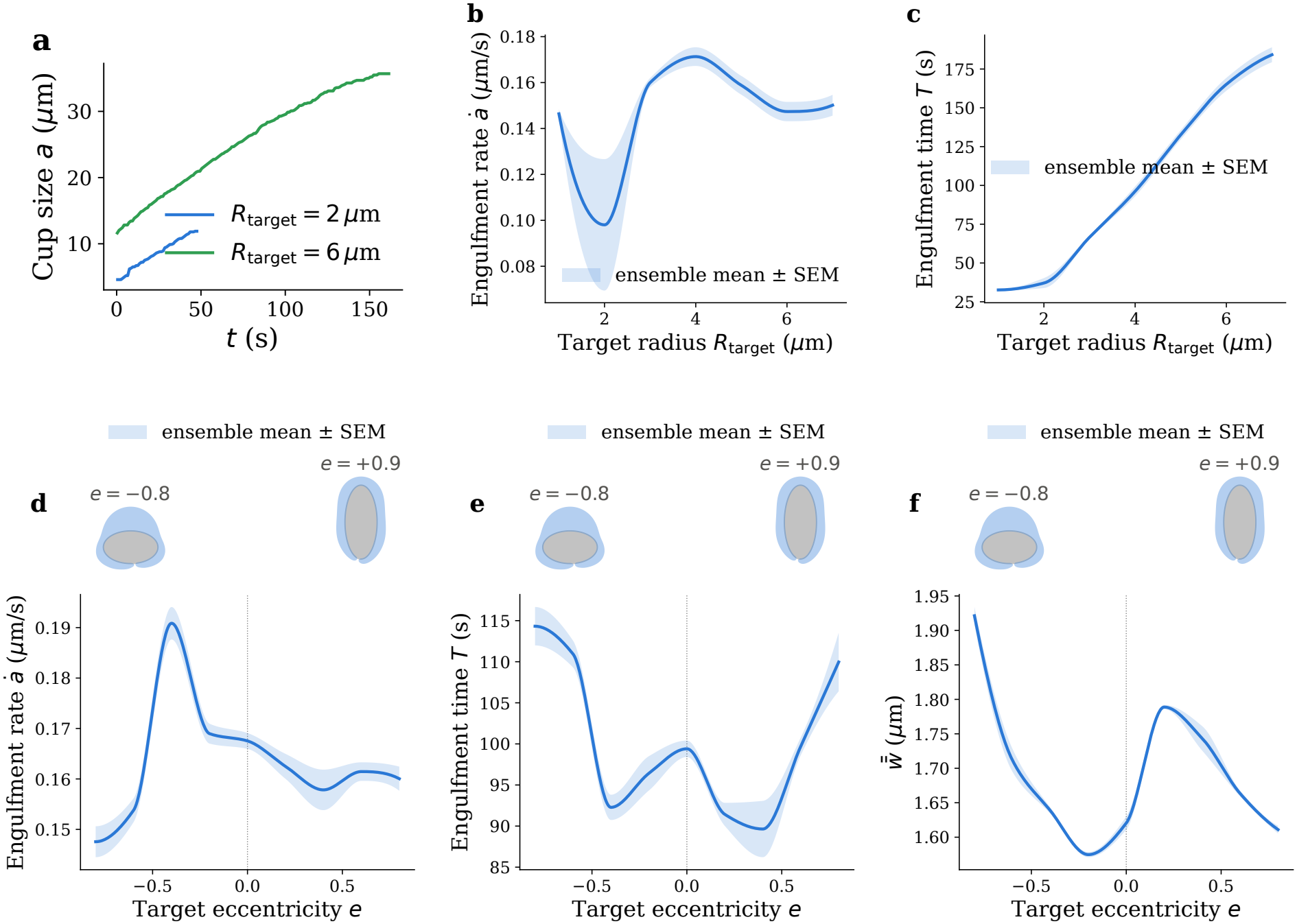
Effect of target size and shape on engulfment. **a,** Cup size *a*(*t*) for target radii *R*_target_ = 2, 5 and 10 *µ*m. One representative run is shown for each radius. **b,** Engulfment rate *ȧ* as a function of target radius, using *N* = 20 replicates. **c,** Total engulfment time *T* as a function of target radius, using *N* = 20 replicates. **d,** Engulfment rate as a function of target eccentricity at fixed surface area, from oblate (negative) through spherical (0) to prolate (positive) targets. *N* = 20 replicates are shown, together with representative shapes at the two extremes. **e,** Total engulfment time as a function of target eccentricity at fixed surface area, using *N* = 20 replicates. **f,** Time-and-cup-averaged pseudopod width as a function of target eccentricity at fixed target volume, using *N* = 20 replicates. Representative shapes are shown at the two extremes.

We next consider target shape. We vary eccentricity at fixed surface area, moving from oblate through spherical to prolate targets. The engulfment rate is highest for a moderately oblate target, around *e ≈ −*0.4 (Fig. 6d). It then falls back towards the spherical value and rises only slightly on the prolate side. One possible explanation is that the sharper curvature at the first contact point of a moderately oblate target helps to initiate local pseudopod growth. The engulfment time is also non-monotonic (Fig. 6e). The most extreme oblate and prolate targets take longest to engulf, but the sphere is itself a local maximum between two minima at moderate positive and negative eccentricity. This differs from our earlier energy-based model, where the shape dependence was different.^6^ We return to this comparison in the Discussion. At fixed surface area, pseudopod width decreases slightly as the target becomes more elongated (Supplementary Fig. S5a). At fixed target volume, the dependence is again non-monotonic, with maxima and minima on both sides of the sphere (Fig. 6f). The two sweeps cannot be compared directly because surface area and volume cannot both remain fixed as eccentricity changes. Thus target shape affects engulfment, but the dependence is not a simple monotonic one.

Finally, we ask whether an angled target rotates during engulfment. An elliptical target initially tilted by 15*^◦^* shows almost no change in orientation at any of the three eccentricities tested (Supplementary Information). Two traces remain constant to within numerical noise and the third changes by only about 0.01*^◦^*. Thus, in our model, the cell engulfs an off-axis target by changing the direction of pseudopod growth around it rather than by rotating the target.

### Deformable targets

Finally, we allow the target itself to deform. We keep the enclosed area fixed, give the perimeter a small amount of slack and refine the target mesh so that local deformation can be resolved (Materials and Methods). The advancing cup then produces a small but reproducible flattening at the cell-target contact point (Fig. 7). This is related to recent work on passive wrapping of deformable anisotropic microgels by lipid membranes, ^28^ but here the target deforms during active, actin-driven engulfment. We find the perhaps surprising result that the local deformation becomes larger as the target bending rigidity *C*_c_^target^ is increased. The radius variation rises from about 0.008 *µ*m, or 0.2% of the 4 *µ*m target radius, at the lowest rigidity to 0.080 *µ*m, or about 2%, at the highest.

**Figure 7:**
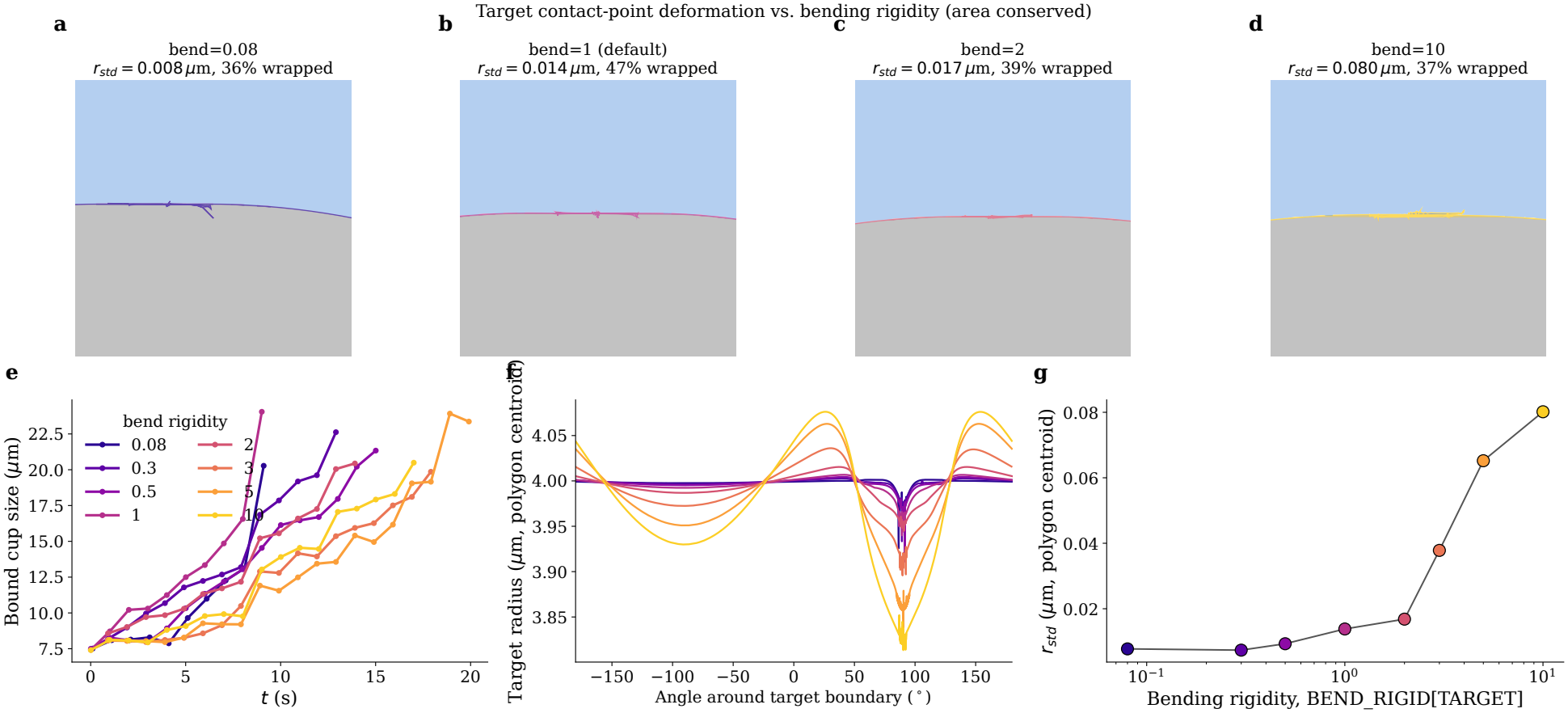
Deformation of a soft target as a function of bending rigidity. The target area is held fixed while its perimeter is given modest slack by setting 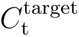 two-fold below its rigid value. Eight values of target bending rigidity 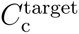 are tested over more than two orders of magnitude. **a-d,** Cell (blue) and target (grey) at four representative bending rigidities when 36-47% of the target circumference has been wrapped. The panels are enlarged around the cell-target contact point. The target radius variation *r*_std_ is calculated relative to the area-weighted polygon centroid. **e,** Bound cup size against time for all eight bending rigidities. **f,** Target radius against angle around the boundary for the same eight simulations. **g,** Contact-point deformation depth *r*_std_ as a function of target bending rigidity.

This behaviour can be explained by how the available excess perimeter length is distributed along the target boundary. At low bending rigidity, the target can fold easily around its whole boundary, so the extra length is spread over many small ripples. At high bending rigidity, bending is expensive except where the advancing cup applies a local compressive force. The same extra length is therefore concentrated into a deeper deformation at the contact point. We see this deformation at every bending rigidity tested. For a rigid target with the same contact geometry it is absent to within numerical noise.

Here, we present an exploratory computational model of soft-target phagocytosis, intended to illustrate the potential effects of target deformability. Two numerical changes were needed to make the calculation stable. First, the curvature force becomes singular when the local radius of curvature approaches zero, so we set a lower limit equal to the target mesh spacing. Second, the mesh used for rigid targets was too coarse to resolve local buckling, so we refined the target mesh without changing the cell mesh. Both changes are used only in this subsection (Materials and Methods). We also found that the simple mean of the vertex positions gives a biased estimate of target deformation when the vertex density becomes uneven. We therefore calculate all deformation relative to the area-weighted polygon centroid. We do not fit this extension to experimental data and do not use it elsewhere in the paper.

### Push-out and its parametric origin

We can also explain the transient bead push-out directly from the activator-inhibitor system. Immediately after binding, the activator and inhibitor concentrations overshoot their steady-state values before the organised pseudopod front forms (Supplementary Fig. S5d). This transient drives the initial outward motion of the bead, so we do not need to add another mechanical force. Both the inhibitor production rate *β* and inhibitor lifetime *τ_B_* control the size of the overshoot. We therefore define a push-out parameter *P*

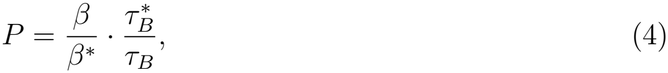

where *β^∗^* and *τ_B_^∗^* are the fitted values for the opsonised-bead condition. The fitted model therefore has *P* = 1. Reducing inhibitor production or increasing inhibitor lifetime makes *P* smaller. This increases the transient overshoot without greatly changing the final steady state (Supplementary Fig. S5d). The bead then moves further away from the cell and takes longer to begin net pull-in. By changing this one parameter, we can move continuously from the small push-out measured for opsonised beads to a much larger zymosan-like response. We discuss the biological interpretation below.

## Discussion

We have combined macrophage and neutrophil experiments with a mechanical model to study engulfment over a six-fold range in target radius. The two datasets show a similar pattern. Engulfment rate and pull-in speed change relatively little with target size, whereas pseudopod width and total engulfment time increase overall. The model reproduces these trends. It also shows that the same actin-signalling description can be used for both phagocyte types if cortical tension is changed. This agrees with the qualitative behaviour reported previously for neutrophils.^2,3^ However, the size dependence differs from our earlier energy-based model, which predicted an intermediate target size with the shortest engulfment time.^6^ Here the engulfment time increases throughout the range studied. This discrepancy may be attributable to the model’s explicit separation of passive membrane mechanics and actin-driven protrusive forces. Furthermore, the fixed reaction–diffusion length scale assumed in the model may not adequately capture the dynamics of phagocytosis for targets substantially smaller than those investigated here. Experiments below the present minimum radius of 1.8 *µ*m will be needed to determine whether a small-target optimum exists.

The parameter sweeps show three different ways in which engulfment can fail (Fig. 8). First, poor actin kinetics can prevent the activator-inhibitor front from maintaining a directed pseudopod, so the cup stalls partway through engulfment (Fig. 8a-d). Second, sufficiently high cortical tension can resist the actin force strongly enough to stop cup growth (Fig. 8e-h). Third, a target that is too large relative to the cell can prevent final closure even after much of the target has been wrapped (Fig. 8i-l). The latter case corresponds to frustrated phagocytosis^20^ in our model and agrees with the size-dependent stalling reported for Fc*γ*R-mediated phagocytosis by van Zon et al.^4^ Thus, biochemical failure, excessive mechanical resistance, and geometric frustration can each impede engulfment, albeit through distinct underlying mechanisms.

**Figure 8:**
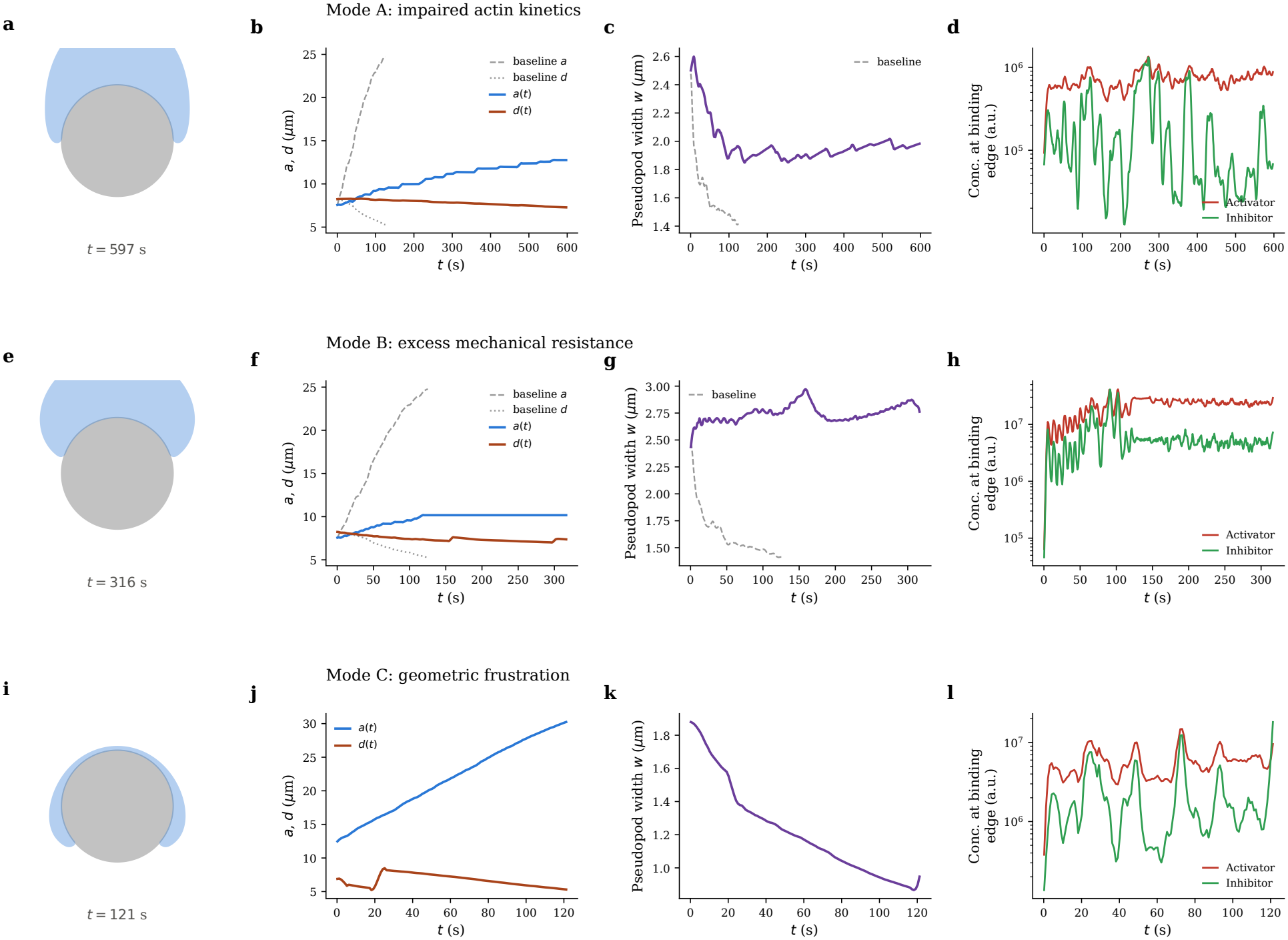
Three modes of failed engulfment in the model. Each row shows a representative simulation using the converged neutrophil parameters with one mechanism moved away from its fitted value. Columns show the boundary shape at the last physically sound frame, cup size *a*(*t*) and cell-target distance *d*(*t*) where shown, cup-averaged pseudopod width *w*(*t*), and activator and inhibitor concentration at the leading unbound vertex next to the cup. **a-d,** Mode A: impaired actin kinetics, with *γ* reduced from 9.32 *×* 10^6^ to 1.0 *×* 10^5^ (Fig. 5b). Cup growth slows and stops at 51% of the target circumference by *t* = 559 s, remaining unchanged for the rest of the 597 s simulation. **e-h,** Mode B: excess mechanical resistance, with *C*_t_ = 1.5 compared with the fitted value 0.0386 (Fig. 4e). Cup growth stops at 41% of the target circumference by *t* = 116 s and remains unchanged for more than 200 s. **i-l,** Mode C: geometric frustration, with *R*_cell_ = 3 *µ*m and *R*_target_ = 6.5 *µ*m. The cup reaches 74% of the target circumference by *t* = 121 s before becoming numerically unstable as the two fronts approach closure. This parameter combination fails in all six random-seed replicates in the radius sweep. Modes A and B therefore show genuine arrest, whereas Mode C shows substantial partial engulfment followed by a late geometric instability.

The influence of target geometry is more complex than that predicted by the earlier energy-based model.^6^ With *N* = 20 replicates, the sphere is not the fastest shape to engulf. Instead, engulfment time has a minimum on both the oblate and prolate sides, with the sphere forming a local maximum relative to nearby shapes. There are at least two possible reasons for this difference. First, the present model contains a spatial actin front, so local curvature can alter pseudopod formation as well as the energetic cost of wrapping. This may explain the local maximum in engulfment rate for moderately oblate targets. Second, noise matters. Our earlier single-run sweep looked much more monotonic, showing that one simulation at each parameter value can hide the structure seen in the ensemble results. It would therefore be useful to repeat the energy-based calculation with comparable noise ensembles before deciding whether the two models differ quantitatively.

The push-out of our opsonised beads is much smaller than the large and sustained push-out reported for neutrophils engulfing zymosan.^2,3^ In our model the push-out parameter *P* changes only the inhibitor kinetics; it does not introduce a new force. A smaller *P* could therefore represent zymosan activating a different recognition pathway, such as dectin-1 signalling,^29^ with weaker or slower negative feedback on actin polymerisation than the Fc*γ*R/anti-BSA pathway studied here. The model predicts that reducing inhibitor production or increasing inhibitor lifetime is enough to change a small bead-like push-out into a much larger zymosan-like response. This explanation does not require an additional protrusive force.^3^

The deformable-target result is also only a proof of principle. A circular target needs some excess perimeter before it can buckle while keeping its area fixed. This geometric constraint is consistent with that established in classical vesicle-shape theory.^17–19^ Sadhukhan et al. recently considered a much more detailed soft-target model, coupling actin and curvature and finding distinct biting, pushing and full-engulfment regimes.^30^ We do not try to reproduce these regimes. We consider only one target size and one measure of local flattening. Even so, both models show that target deformability can affect engulfment mechanically. There is also a numerical point worth noting. The unweighted mean of the vertex positions gives a biased target centre when the vertex density becomes non-uniform. Using the area-weighted centroid mitigates this challenge.

It is also important to point out several limitations of the model. One limitation of the present model is the treatment of cortical tension and actin activity as independent variables, despite their close mechanistic coupling in biological cells. Allowing *C*_t_ to depend on the local activator concentration would provide a more direct link between cortical tension and pseudopod growth. We also keep the resting area *A*_0_ and volume *V*_0_ fixed during engulfment. Letting these quantities change could represent membrane trafficking or active volume regulation and would test whether membrane supply helps set the largest target that can be engulfed. The analysis of deformable targets is subject to further limitations. Future work should extend this analysis to the range of target sizes and geometries considered for rigid particles, enabling a systematic comparison with experimental observations of engulfment involving deformable targets. Furthermore, these simulations use a simplified analytical formulation of the curvature force to improve numerical stability during pronounced local buckling. A systematic comparison of the two curvature formulations is therefore warranted to assess their consistency and establish the robustness of the deformable-target model before further development.

## Conclusion

Across target radii of 1.8-10.7 *µ*m and two phagocyte types, we find that engulfment rate and bead pull-in speed change relatively little with target size, whereas pseudopod width and total engulfment time increase overall. A vertex model containing cortical tension, membrane curvature, volume conservation, receptor-ligand binding and a spatial reaction-diffusion model of actin reproduces the main experimental trends. The actin kinetics are especially important in deciding whether engulfment succeeds. In contrast, the passive mechanical parameters mainly change the speed and shape of a cup that has already formed. Noise ensembles also reveal non-monotonic responses to cortical tension, target eccentricity and the reaction-diffusion diffusion constants that are difficult to see from single simulations. The same actin system explains the transient bead push-out without adding another mechanical force. Allowing the target to deform also shows that a small amount of excess perimeter is enough for the advancing cup to produce local deformation. Our model therefore provides an elegant way to ask which targets a phagocyte can engulf, how long engulfment will take, and how changes in cell mechanics or actin regulation alter the outcome. These questions are particularly relevant when designing particles that are intended either to promote or avoid phagocytic uptake.

## Materials and Methods

### Cells and beads

We cultured mouse RAW 264.7 leukaemic monocyte/macrophage cells in RPMI medium supplemented with 1% penicillin-streptomycin and 10% foetal bovine serum. Cells were seeded into 35 mm glass-bottom imaging dishes at approximately 60% confluence 24 h before each experiment. For the main experiments we used polystyrene beads of radius *R* = 6.3 and 10.7 *µ*m, with *N* = 6 and 8 engulfment events respectively. We also collected data at a smaller preliminary bead radius (*N* = 6). Beads were opsonised using a three-layer coating. We first incubated them with bovine serum albumin (BSA, 16 mg mL*^−^*^1^ in MES buffer) for 48 h at 4 *^◦^*C. We then added mouse monoclonal anti-BSA antibody (Abcam ab79827, 20 µg mL*^−^*^1^ in MES) for 2 h at room temperature or overnight at 4 *^◦^*C, followed by Alexa-488-conjugated goat anti-mouse secondary antibody (Abcam ab150113). Beads were pelleted and washed by centrifugation at 14,000 rpm for 6 min between each stage. We also labelled the beads with pHrodo Red succinimidyl ester. This dye becomes fluorescent at low pH and was used to confirm internalisation by acidification of the nascent phagosome.

On the day of imaging we replaced the culture medium with pre-warmed CO_2_-independent medium at 37 *^◦^*C, supplemented as above and containing opsonised beads at 2 µL mL*^−^*^1^. Individual beads were collected by suction and placed directly onto an adherent macrophage using a glass capillary micropipette. Pipettes were pulled in-house with a P-1000 Sutter Micropipette Puller System and positioned with a motorised micromanipulator. This allowed us to start phagocytosis at a defined time and position. We imaged the cells on a Leica DMi8 microscope using brightfield microscopy, a 63*×* oil-immersion objective and a heated stage at 37 *^◦^*C. Images were acquired at 5 frames per second, corresponding to a 200 ms frame interval, with 1280 *×* 1024 pixels at 0.2 *µ*m per pixel. We analysed the images in FIJI/ImageJ and with an in-house Python workflow.

### Image Analysis

We analysed the images using a combination of automated object detection and manual measurements. Manual measurements were used where automatic detection was unreliable. Time-lapse .lif files were imported using Bio-Formats, and the physical pixel size was read from the image metadata. This agreed with the 0.2 *µ*m per pixel calibration used during acquisition. Each video was then cropped to a fixed rectangular region containing the interacting cell and particle throughout the event.

For automated detection, each frame was processed using contrast-limited adaptive histogram equalisation (CLAHE; clip limit 20, tile grid 10 *×* 10).^31^ We then applied a bilateral filter with diameter *≈* 10 px and colour and spatial sigma *≈* 25-35 px. Gaussian and median filters were also tested but blurred the cell and bead boundaries. Edge-enhanced images were generated using the Farid filter.^32^ These steps improved subsequent detection of the particle and cell geometry using the Circle Hough Transform. We also identified the pseudopod base manually in each frame. This was defined as the point along the cell contour where the curvature changed sign and was used as the reference for the manual cup measurements described below.

### Cell and particle size and cell-particle distance

The particle centre and radius were found in each frame using a Circle Hough Transform (CHT) applied to the processed image. The cell centre and radius were estimated in the same way from the edge-enhanced image, with the non-circular cell outline approximated by a circle. We then calculated the Euclidean distance between the cell and particle centres and converted it to physical units. Because CHT detection varies slightly between frames, the raw distance trace was smoothed with a moving average before calculating *ḋ*.

### Projected cell perimeter and area

Projected cell perimeter and area were measured manually in FIJI/ImageJ by tracing the cell outline in the CLAHE-enhanced and edge-enhanced images. Each measurement was repeated three times per frame and the mean of the three measurements was used.

### Cup base angle

The cup base angle was measured using two tangents at the pseudopod base, one along the main cell body and one along the extending pseudopod. The angle between these lines was measured manually in FIJI/ImageJ. Each frame was measured three times and the mean value was used.

### Cup size

Cup size *a*(*t*) was defined as the arc length of cell membrane already wrapped around the particle. It was measured manually in FIJI/ImageJ at selected time points by tracing the bound cell-particle interface from the pseudopod base. We used a manual measurement because automated boundary detection could not reliably distinguish the bound cup from the rest of the cell boundary.

### Pseudopod width

Pseudopod width was measured manually from the pseudopod base to the tip at intervals of 0.1 *µ*m. Measurements within each frame were averaged to give the cup-averaged width. This value was then averaged over time to obtain the time-and-cup-averaged pseudopod width.

### Averaging across replicates

Individual engulfment events have different durations. We therefore converted all traces (*a*, *d*, *w̄*, cell perimeter, cell area and cup base angle) from absolute time to percentage completion from 0-100%. Each trace was linearly interpolated onto a common set of percentage points before averaging across replicate events. This avoids having to truncate all experiments to the duration of the shortest event.

### Vertex model implementation

We represented the cell and target boundaries by vertices connected by edges with target length Δ*L* = 0.2 *µ*m. We added vertices when the local spacing exceeded 2Δ*L* and removed them when it fell below 0.5Δ*L*. The out-of-plane thickness *h*_cell_ was fixed to the cell diameter, as required by the finite-prism approximation.^13^ We calculated local curvature using the energy-derived force described in Model development and the Supplementary Information. Cell and target vertices became bound when they came within the capture radius *r*_capture_ =0.1 *µ*m. If re-meshing produced a self-intersection, we returned the vertices responsible to their positions at the previous time step.

For the deformable-target simulations, target vertices were allowed to move independently under the same force balance used for the cell. The target volume constant *C*_v_^target^ was kept at the rigid-target value, while the target spring constant *C*_t_^target^ was set to half this value. Two additional numerical changes were made only for these simulations. First, we replaced the energy-derived curvature force with a simpler analytic form that is linear in 1*/R*, because this was more stable during sharp local buckling. The radius of curvature was not allowed to fall below the target edge length, removing the singularity as *R →* 0 without changing the force where curvature is resolved by the mesh. Second, the target mesh was refined to an edge length of 0.03 *µ*m, while the cell mesh and all other simulations were unchanged. Target deformation was measured relative to the area-weighted polygon centroid, 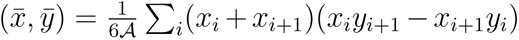, where *A* is the signed enclosed area. We used the area-weighted centroid because the unweighted mean of vertex positions becomes biased when vertex spacing is non-uniform.

We solved the activator-inhibitor reaction-diffusion equations by finite differences on a fixed lattice with spacing Δ*x* = 0.1 *µ*m. At each time step we mapped the moving cell boundary onto the lattice using Bresenham’s line algorithm and identified the cell interior with a flood fill. Lattice sites were added or removed from the Moore neighbourhood as the boundary moved, with a no-flux condition at the membrane. We advanced the vertex positions and lattice concentrations using a fixed time step Δ*t* = 10*^−^*^3^ s. Vertex motion was over-damped and the reaction-diffusion equations were integrated explicitly. We also included a stochastic term in the vertex dynamics to represent thermal membrane fluctuations. The twelve parameters listed in Model development and Table S1 were fitted separately for each phagocyte type by minimising Eq. 5 with the Adam optimiser, using learning rate *α̂* = 0.05, *β*_1_ = 0.9, *β*_2_ = 0.999 and *ɛ* = 10*^−^*^8^. We estimated parameter gradients by finite differences and repeated the optimisation from several initial parameter sets to reduce the chance of converging to a poor local minimum.

### Parameter estimation

These parameters were estimated using the Adam gradient-descent method.^11^ For each phagocyte type *c ∈ {*neutrophil, macrophage*}*, we minimise the loss

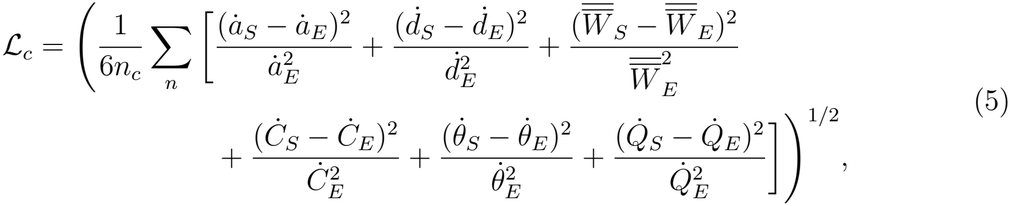

Here subscripts *S* and *E* denote simulated and experimental values. *Ċ* is the growth rate of the projected cell circumference, *θ̇* is the rate of change of the cup base angle, and *Q̇ ≡ d*(*dw/ds*)*/dt* is the rate of change of the pseudopod-width gradient along the cup. The sum is taken over the *n_c_* bead radii available for each phagocyte type. For neutrophils, *n_c_* = 3 with *R* = 1.8, 2.3 and 3.1 *µ*m, using the measurements of Herant et al.^2,3^ For macrophages, *n_c_* = 2 with *R* = 6.3 and 10.7 *µ*m, using our measurements. In this formulation the model is fitted separately to the two phagocyte types, allowing both mechanical and biochemical parameters, including *C*_t_, *C*_c_ and *C*_v_, to differ. We compare the resulting parameter sets in the Model results section. We do not include the total engulfment time *T* or push-out distance *d*_max_ in the loss. Because cup growth is close to linear in time, *T* is largely determined by *ȧ* and target size and therefore adds little independent information. The push-out distance is small compared with the other length scales and is a relatively weak fitting constraint given its measurement uncertainty. Both quantities are instead retained as independent checks on the estimated model.

### Statistics

Experimental traces are reported as mean *±* s.d. across independent engulfment events at each bead radius. Rates (*ȧ*, *ḋ*, *Ċ*, *θ̇*, *Q̇*) were obtained from ordinary least-squares fits to individual traces. The time-and-cup-averaged pseudopod width *w̿* was calculated by averaging *w̄*(*t*) over the full event. The human neutrophil values were obtained by re-analysing original dual-micropipette recordings of antibody-opsonised beads of radius *R* = 1.8, 2.3 and 3.1 *µ*m, kindly provided by V. Heinrich, a co-author of the original studies.^2,3^ No new neutrophil imaging was performed here. These re-analysed neutrophil measurements were used as fitting targets for the neutrophil-specific parameter set in Eq. 5.

## Supporting information

1. **Supporting Text S1** - The full parameter sensitivity analysis, and the estimated and literature-derived model parameters

2. **Supporting Movie S2** - A side-by-side comparison of experiment, simulation and activator distribution

