## Supporting text S1 for "Will This Particle Be Engulfed? Predicting the Mechanics of Phagocytosis"

Will this particle be engulfed? A predictive vertex model of phagocytosis


#### Note on scope

This Supplementary Information accompanies the main text and provides: (i) a brief comparison of the preliminary macrophage bead radius $R \approx 2.5\ \mu$m against the two headline radii reported in the main text; (ii) a comprehensive parameter-sensitivity sweep, covering engulfment rate, total engulfment time and pseudopod width for every cell-mechanical and reaction–diffusion parameter in the model, together with a full sweep over target size and shape; (iii) a summary of the pharmacological interpretation of the reaction–diffusion parameters; (iv) detailed derivations of the vertex-model forces, the actin reaction–diffusion network and the fixed in-plane lattice used to couple it to the moving cell boundary; and (v) a listing of the model's fixed, seed and previously fitted parameters.

#### 1 The preliminary $R \approx 2.5\ \mu$m macrophage data

The cell-bead distance, cell circumference, cell area, cup base angle and cup width trends for the two headline macrophage bead radii ($R = 6.3,\ 10.7\ \mu$m) are shown in main-text Fig. 1b–g and are not repeated here. This section instead summarises how the third, smaller and more preliminary macrophage bead radius ($R \approx 2.5\ \mu$m, $N = 6$ events, main text Experiments section) compares to those two, without re-plotting the shared quantities.

Across all five tracked descriptors, the $R \approx 2.5\ \mu$m trace sits systematically below the two larger radii at matched percentage engulfed, consistent with it being the smallest bead studied: cup-averaged pseudopod width is thinner throughout (time-and-cup-averaged $\overline{\overline{w}} \approx 1.22\ \mu$m, against 2.57 and 2.12 $\mu$m at $R = 6.3$ and 10.7 $\mu$m, the values used as fitting targets in Eq. 4 of the main text), cup base angle rises more slowly and reaches a lower final value ($\theta \approx 154^\circ$ at full engulfment, against $168^\circ$ and $163^\circ$ at $R = 6.3$ and 10.7 $\mu$m), and projected cell circumference is both smaller in magnitude and flatter over the course of engulfment (rising from $\approx 54$ to 73 $\mu$m at $R = 2.5\ \mu$m, against 69–115 $\mu$m at $R = 6.3\ \mu$m and 65–151 $\mu$m at $R = 10.7\ \mu$m). These trends are broadly the extrapolation of the two-radius pattern already visible in main-text Fig. 1 to a smaller target, rather than a qualitatively distinct regime. We do not show error bars or a replicate-level figure for this radius, since $N = 6$ single-event traces do not support a mean-and-SEM presentation of the same kind as the two headline radii; the values above are event-level or, where noted, single-event.

### 2 Parameter sensitivity of the vertex model

Figures S1–S3 show, respectively, the engulfment rate $\dot{a}$, the total engulfment time $T$ and the time-and-cup-averaged pseudopod width $\overline{\overline{w}}$ as each of twelve cell-mechanical and reaction–diffusion parameters is varied in turn about a representative operating point, with all other parameters held fixed (the binding constant $C_b$ is not swept here). Qualitative trends are discussed in the Model Results section of the main text (Cell mechanical characteristics and Actin kinetics subsections). All twelve parameters – $\gamma$, $\beta$, $C_a$, $D_A$, $D_B$, activator lifetime $\tau_A$, inhibitor lifetime $\tau_B$, $C_t$, $C_c$, the cytosolic volume constant $C_v$, $C_d$ and cell radius $R_{\text{cell}}$ – show an $N = 20$-replicate noise-ensemble mean ± SEM, the same methodology used for the corresponding main-text figures (Materials and Methods). An earlier, pre-refit single-run sweep of $\tau_B$ and $C_v$ existed but used a different, superseded version of the simulation code and parameter set (predating the numerical bug fixes and the converged neutrophil fit described in Section 8), so it was not directly comparable to the other panels and has been replaced here by a fresh $N = 20$ ensemble collected on the current, corrected model. As for $\beta$ elsewhere in this figure set, replicates for $\tau_B$ and $C_v$ that reached the model's early-stopping criterion within a few seconds (a technically well-defined but physically meaningless linear-regression rate over a near-instant transient) are excluded from the ensemble mean.

#### 2.1 Pharmacological interpretation of the reaction–diffusion parameters

Table S1 summarises the mapping, discussed in the Model Results section of the main text, between drugs commonly used to perturb actin dynamics experimentally and the reaction–diffusion parameter(s) each is predicted to affect in the model. This mapping follows directly from each drug's known biochemical target and the parameter sensitivities of Figs. S1–S3.

Table S1: Predicted correspondence between actin-targeting drugs and reaction–diffusion model parameters.

| Drug | Biochemical target | Model parameter(s) affected |
| --- | --- | --- |
| Latrunculin B | Sequesters G-actin monomers | $\gamma \downarrow$ |
| Cytochalasins | Cap fast-growing end of F-actin | $\gamma \downarrow$ |
| Jasplakinolide | Stabilises F-actin, promotes polymerisation | $\gamma \uparrow$ (or $\beta \downarrow$) |
| Blebbistatin | Inhibits myosin II ATPase activity | $C_a \downarrow$ |
| Pentabromopseudilin | Inhibits myosin motor activity | $\beta \uparrow$, $\tau_B \uparrow$ |
| CK-666 | Inhibits Arp2/3 complex | $\beta \uparrow$ |
| Lactacystin, MG132 | Inhibit proteasomal degradation | $\tau_A \uparrow$, $\tau_B \uparrow$ |

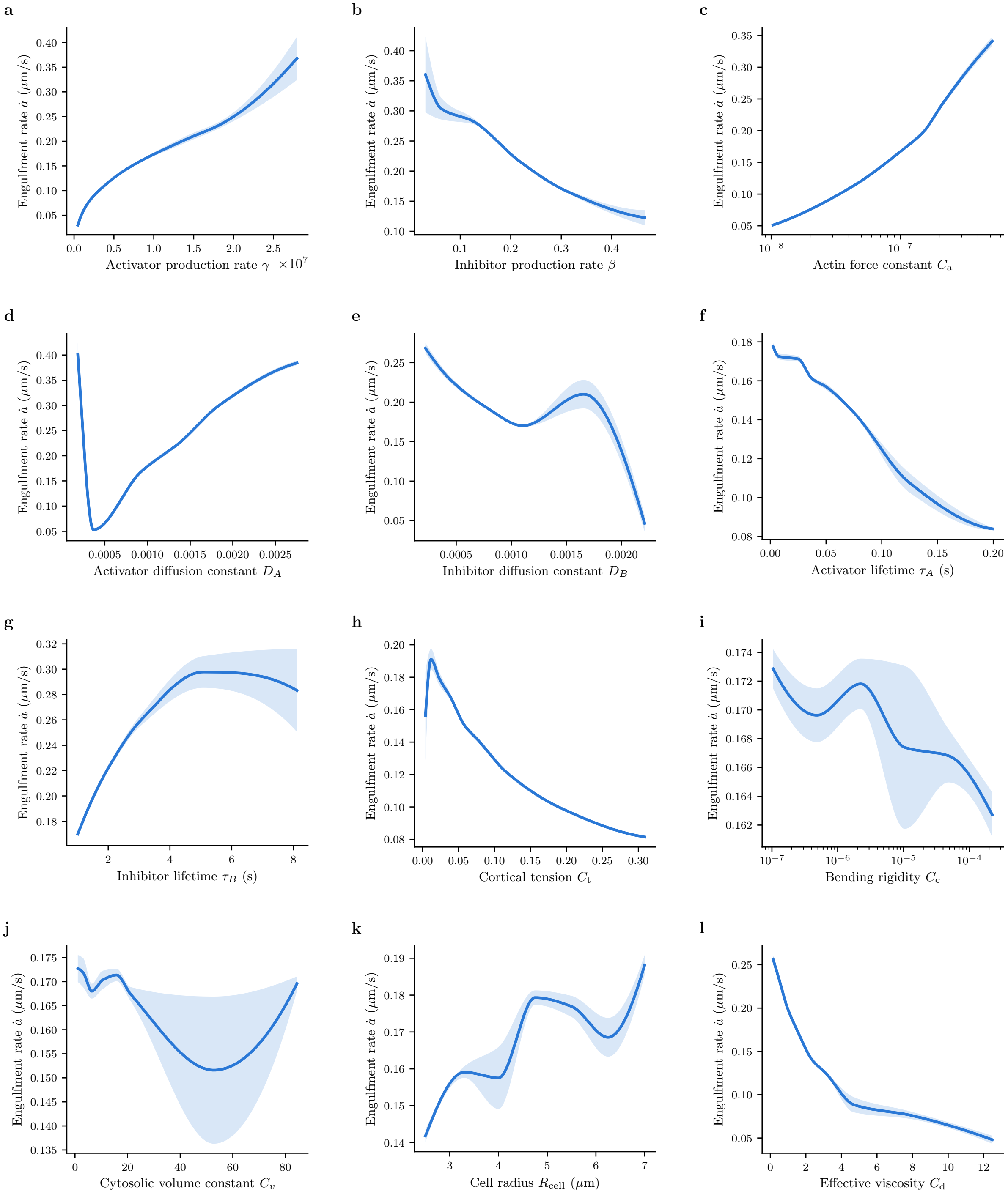


Figure S1: **Engulfment rate $\dot{a}$ as a function of each model parameter in turn**, with all other parameters fixed at their fitted/literature values. **a,** Activator production rate $\gamma$. **b,** Inhibitor production rate $\beta$. **c,** Actin force constant $C_a$. **d,** Activator diffusion constant $D_A$. **e,** Inhibitor diffusion constant $D_B$. **f,** Activator lifetime $\tau_A$. **g,** Inhibitor lifetime $\tau_B$. **h,** Cortical tension constant $C_t$. **i,** Bending rigidity $C_c$. **j,** Cytosolic volume constant $C_v$. **k,** Cell radius $R_{\mathrm{cell}}$. **l,** Effective viscosity $C_d$ (our proxy for cell type). All panels show noise-ensemble mean $\pm$ SEM (main text above).

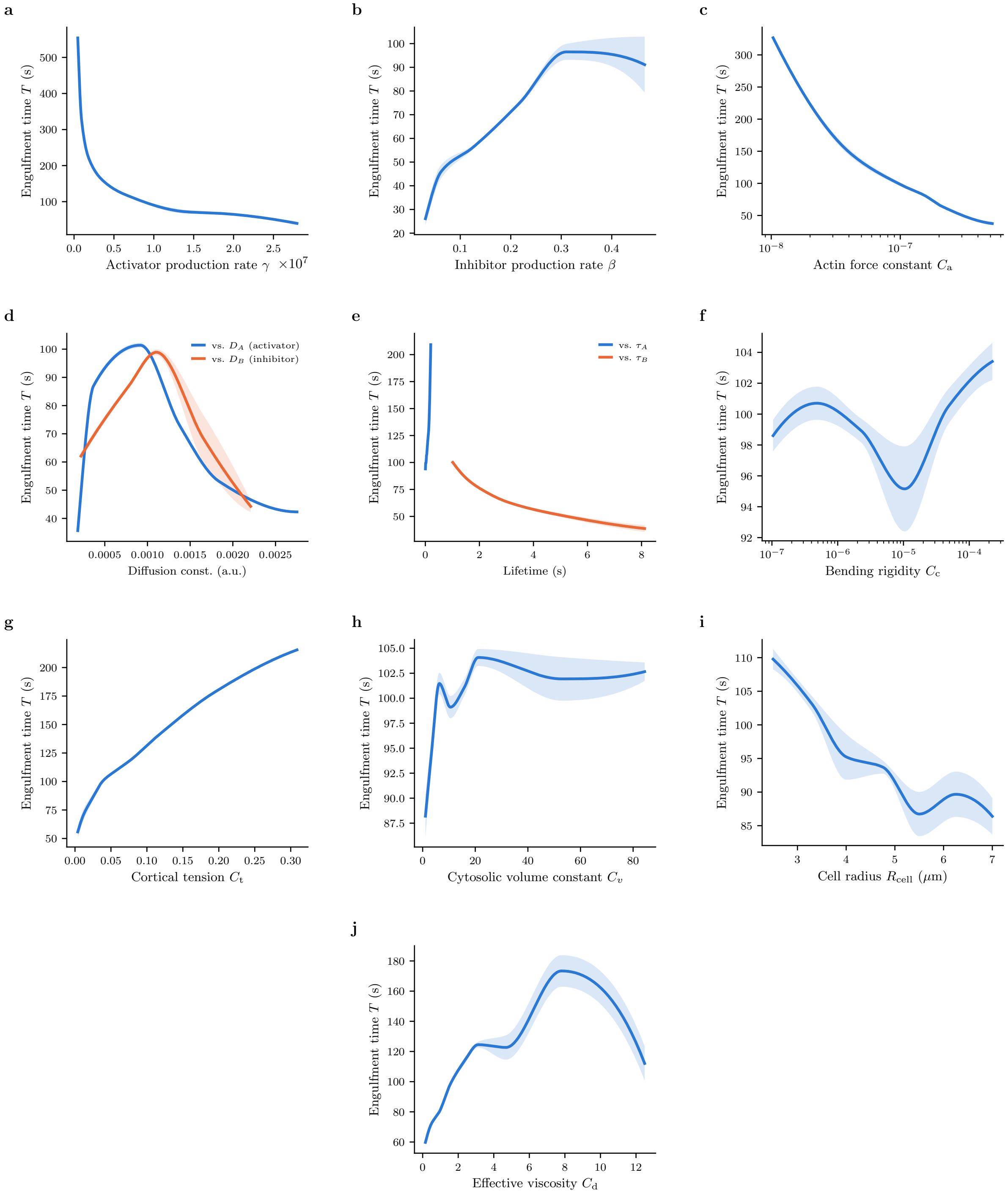


Figure S2: **Total engulfment time $T$ as a function of each model parameter in turn**, same operating point as Fig. S1. **a,** Activator production rate $\gamma$. **b,** Inhibitor production rate $\beta$. **c,** Actin force constant $C_a$. **d,** Diffusion constants $D_A$ and $D_B$ (combined). **e,** Lifetimes $\tau_A$ and $\tau_B$ (combined). **f,** Bending rigidity $C_c$. **g,** Cortical tension constant $C_t$. **h,** Cytosolic volume constant $C_v$. **i,** Cell radius $R_{\mathrm{cell}}$. **j,** Effective viscosity $C_d$. All panels show noise-ensemble mean $\pm$ SEM (main text above).

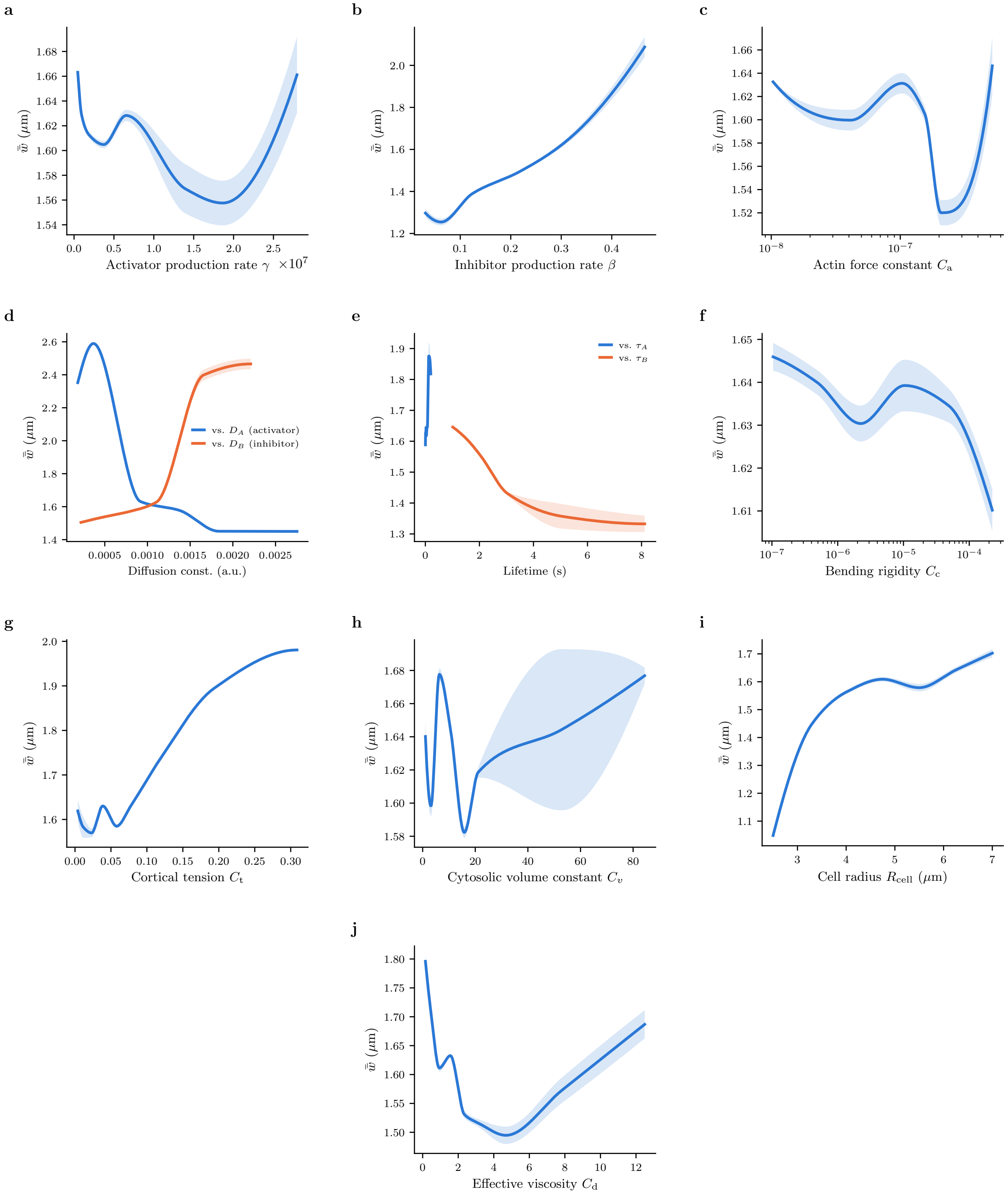


Figure S3: **Time-and-cup-averaged pseudopod width $\overline{\overline{w}}$ as a function of each model parameter in turn**, same operating point and panel order as Fig. S2 (**a**, $\gamma$; **b**, $\beta$; **c**, $C_a$; **d**, $D_A/D_B$ combined; **e**, $\tau_A/\tau_B$ combined; **f**, $C_c$; **g**, $C_t$; **h**, $C_v$; **i**, $R_{\mathrm{cell}}$; **j**, $C_d$). All panels show noise-ensemble mean $\pm$ SEM (main text above).

### 3 Target size and shape

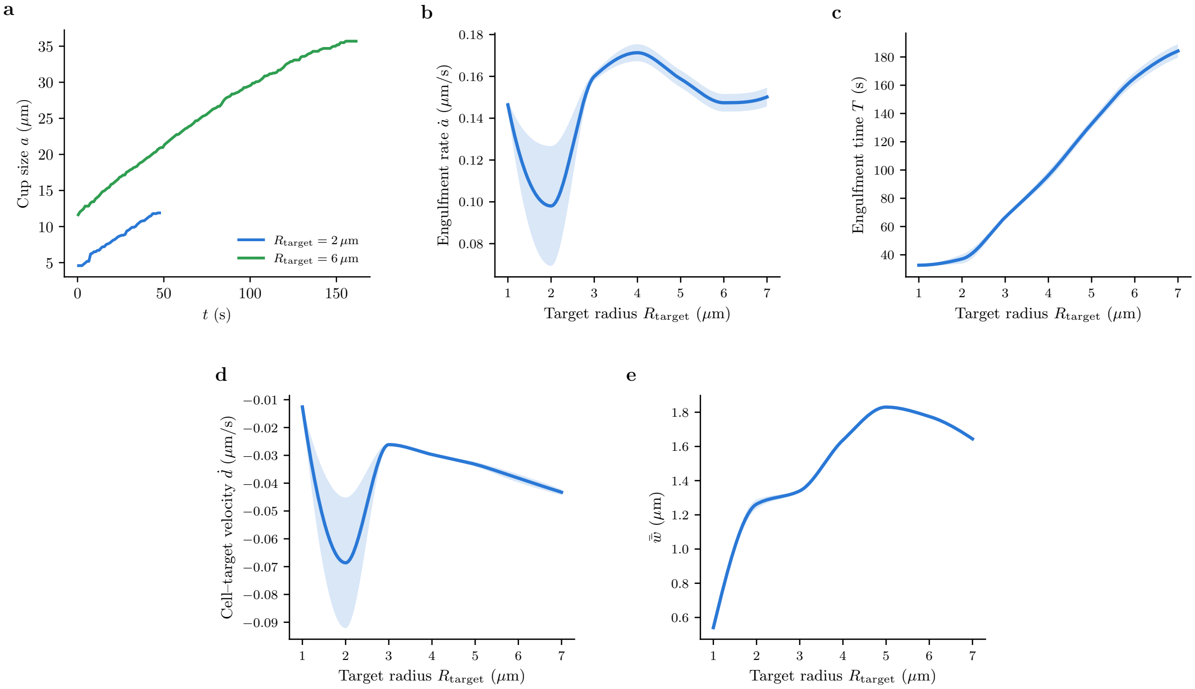


Figure S4: **Sensitivity of engulfment to target radius**, fixed cell size. **a,** Cup size $a(t)$ for small, medium and large target radii (single run per radius, illustrative). **b,** Engulfment rate $\dot{a}$ against target radius (noise-ensemble mean ± SEM). **c,** Total engulfment time $T$ against target radius (noise-ensemble mean ± SEM). **d,** Cell–target centre-to-centre velocity $\dot{d}$ against target radius (noise-ensemble mean ± SEM, $N = 4$–$20$, extracted from the same replicate runs as panel b). **e,** Time-and-cup-averaged pseudopod width $\overline{\overline{w}}$ against target radius (noise-ensemble mean ± SEM).

### 4 Target shape and the push-out transient

Engulfment rate and total engulfment time against target eccentricity at fixed target surface area, and time-and-cup-averaged pseudopod width at fixed target volume, are already shown in main-text Fig. 8d–f and are not repeated here. This section instead shows the three complementary combinations main-text Fig. 8 does not (pseudopod width at fixed surface area; engulfment rate and total engulfment time at fixed target volume), together with the reaction–diffusion origin of the push-out transient.

For reference, the push-out parameter plotted in panel (d) is

$$P = \frac{\beta}{\beta^*} \cdot \frac{\tau_B^*}{\tau_B}, \tag{1}$$

as defined in the Model Results section of the main text (Eq. 5 there).

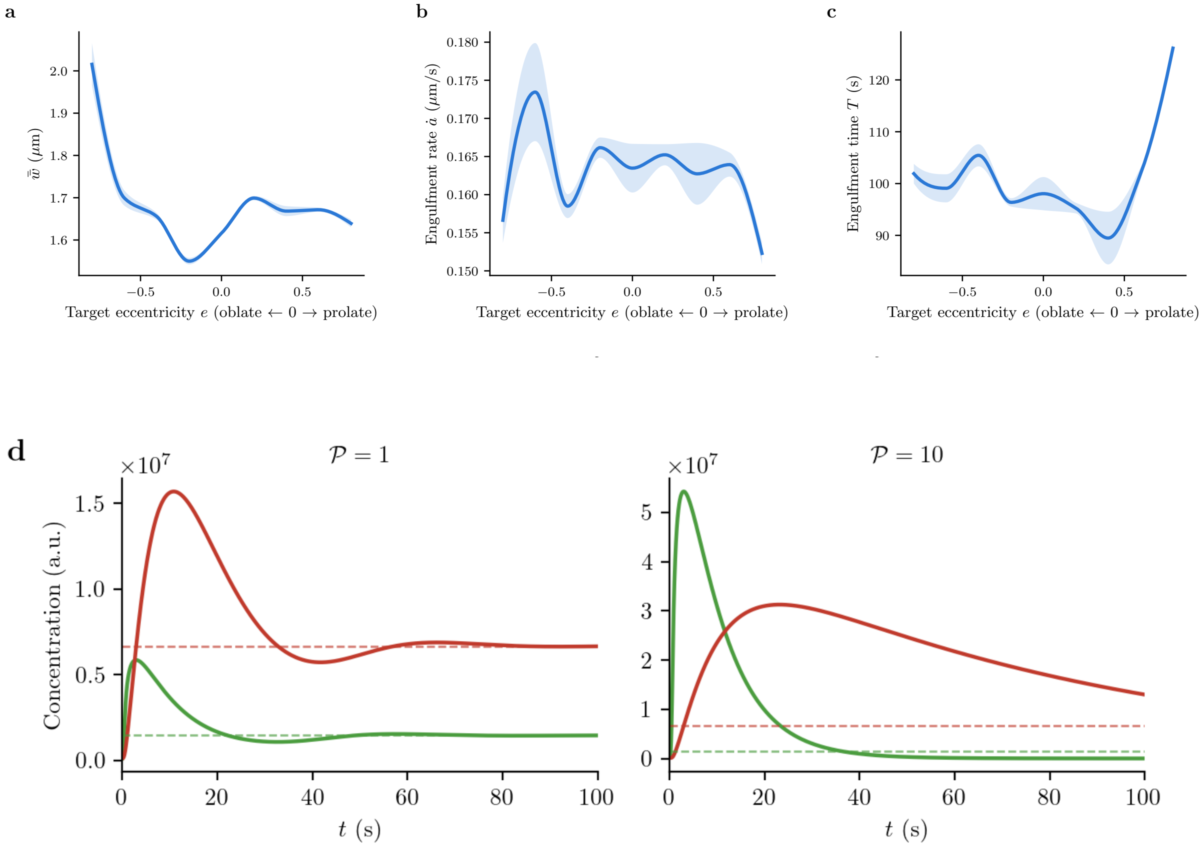


Figure S5: **Target shape dependence not shown in the main text, and the reaction–diffusion origin of push-out.** All ensemble panels (**a–c**) use the same $N = 20$-replicate noise-ensemble mean ± SEM methodology as main-text Fig. 8, from oblate (disc-like, left) through spherical (eccentricity 0) to prolate (rod-like, right). **a,** Time-and-cup-averaged pseudopod width $\overline{\overline{w}}$ against target eccentricity, at fixed target surface area (complementary to main-text Fig. 8d,e, which are at fixed surface area but show rate and time, not width). **b,** Engulfment rate $\dot{a}$ against target eccentricity, at fixed target volume (complementary to main-text Fig. 8f, which is at fixed volume but shows width, not rate). **c,** Total engulfment time $T$ against target eccentricity, at fixed target volume. **d,** Activator (green) and inhibitor (red) concentration transients, obtained by integrating the well-mixed (no-diffusion, $H(x) = 1$) limit of the reaction–diffusion kinetics of Eqs. 1–2 (main text) from a small initial condition, for two values of an illustrative scaling knob $\mathcal{P}$ that divides both the inhibitor production rate $\beta$ and the inhibitor decay rate $1/\tau_B$ relative to their $\mathcal{P} = 1$ values – *not* the same normalisation as the fitted push-out parameter $P$ of Eq. 1 below, which is kept distinct here to avoid conflating the two. Dashed lines mark each species’ analytic steady state (Section 6), independent of $\mathcal{P}$ by construction. Weakening the inhibitor arm ($\mathcal{P} = 10$, right) gives a much larger, longer-lived activator overshoot (peak $\approx 38\times$ steady state, still relaxing at $t = 100$s) than the $\mathcal{P} = 1$ reference (peak $\approx 4\times$ steady state, damped-oscillatory relaxation within $\sim$60s) – the same qualitative direction as the main text’s $P \to 0$ limit (Eq. 1), since both correspond to weaker/slower inhibition. It is this overshoot that produces the transient bead push-out described in the Model Results section.

### 5 Vertex-model force derivations

This section gives the derivation of each passive mechanical force summarised in the Model development section of the main text, and of the effective viscous force balancing them.

#### 5.1 Tension force

The cell membrane is treated as a linear, integrated elastic domain of constant stiffness, so that a local stretch is transmitted instantaneously across the whole membrane and the tension is proportional to the fractional deviation of the total perimeter $L$ from its relaxed value $L_0$:

$$\sigma_{\mathrm{t}} = C_{\mathrm{t}} \, \frac{L - L_0}{L_0}. \tag{2}$$

Multiplying by the cross-sectional area of action under the finite-prism approximation ($h_{\mathrm{cell}}$, the out-of-plane cell height) gives the tangential force at each vertex,

$$F_{\mathrm{t}} = C_{\mathrm{t}} \, \frac{L - L_0}{L_0} \, h_{\mathrm{cell}}. \tag{3}$$

#### 5.2 Curvature force

An earlier version of this model followed Helfrich [3] directly, taking the bending energy per unit area as

$$e_{\mathrm{c}} = \tfrac{1}{2} C_{\mathrm{c}} (k - k_0)^2 + \bar{C}_{\mathrm{c}} \, k_G, \tag{4}$$

where $k$ and $k_0$ are the local mean and spontaneous curvature and $k_G$ is the Gaussian curvature; by the Gauss–Bonnet theorem the Gaussian-curvature term is a topological invariant and can be dropped for force calculations. Differentiating Eq. 4 with respect to the local radius of curvature $R = 1/k$ under cylindrical geometry gives a force cubic in $k$ and quadratic in the spontaneous curvature $k_0$, $F_{\mathrm{c}} \propto C_{\mathrm{c}} \, (k^3 - k_0^2 k) \, h_{\mathrm{cell}} \, \Delta L$.

The version of the model used for the target throughout this paper, and for both the cell and the target in the Deformable targets subsection (Model results) specifically, instead uses the simpler force law

$$F_{\mathrm{c}} = C_{\mathrm{c}} \, \frac{h_{\mathrm{cell}} \, \Delta L}{R}, \tag{5}$$

directed inward, toward the local centre of curvature, and computed at each vertex from the circumcircle through that vertex and its two neighbours at the fixed arc-length offset $\lambda$ (Materials and Methods). Eq. 5 sets the spontaneous curvature to zero throughout ($k_0 = 0$) and replaces the cubic dependence on $k = 1/R$ implied by Eq. 4 with a force linear in $1/R$. We emphasise that Eq. 5 is *not* the $k_0 = 0$ limit of the Helfrich force above – that limit is still cubic in $k$ – but a deliberately simpler, purely resistive curvature force: it always opposes deviation from a flat membrane, with a magnitude set by the local radius of curvature alone, rather than a preferred (spontaneous) curvature that could in principle be non-zero and vertex-dependent. This removes the need to track, initialise and update a spontaneous-curvature field at every vertex of both the cell and the target boundaries, at the cost of no longer being able to represent an intrinsically curved (as opposed to purely flat-preferring) resting membrane shape; because every fitted cell and target boundary in this paper is either a full engulfment or a simple convex target shape (Model results, Target size, shape and orientation), for which a zero spontaneous curvature is already the appropriate choice, this simplification would not affect any of the rigid-target results reported were it applied there.

For the *cell* in every rigid-target result in this paper – the fitted neutrophil and macrophage parameter sets and every sensitivity sweep in Model results other than Deformable targets – an earlier, historical curvature force implementation is used instead of Eq. 5, in which the force references local shape-derivative terms ($\partial E_A/\partial y_0$, $\partial E_B/\partial y_0$ in the implementation) originally derived for a different purpose (constraining the target's own shape) and applied to the cell instead of the target by a code-level swap that predates this paper. We identified this inconsistency while preparing the Deformable targets subsection, where using Eq. 5 uniformly for both cell and target (rather than this historical formula for the cell) was required to resolve a spurious mesh-scale instability at the advancing cup rim; we report this fix, and its effect, only for that one exploratory subsection here, rather than retrospectively applying it to – and so silently changing – every already-reported rigid-target result in this paper. Unifying the cell's curvature force with Eq. 5 everywhere, and re-establishing the fitted parameter sets and sensitivity sweeps under the corrected, unified force, is identified as a priority for future work (Discussion).

Of several possible force implementations consistent with a curvature force of this general form (a triple force on three vertices; a single inward force on the centre vertex; a pair of outward forces on the two neighbours; a single outward force on the centre vertex), we use the single inward force: it is the simplest to generalise to arbitrary closed shapes and, unlike the single-outward-force alternative, remains numerically stable in regions of high curvature. Even so, the force retains a genuine singularity as $R \to 0$ at a sufficiently sharp local fold, independent of $C_{\mathrm{c}}$; for the rigid-target simulations reported in the main text this is never approached, but for the genuinely deformable target of the Deformable target subsection (Model results), where the target boundary can locally buckle under compression, we additionally floor $R$ at the mesh's own vertex spacing before evaluating Eq. 5, so that curvature is never resolved, or allowed to diverge, at a finer scale than the mesh itself can represent.

#### 5.3 Volume (compressibility) force

The cytosol is treated as a passive, incompressible fluid at constant osmotic pressure, so that the internal pressure is proportional to the fractional deviation of the enclosed area $V$ (in this 2D/finite-prism geometry, an area) from its relaxed value $V_0$:

$$P_{\mathrm{V}} = C_{\mathrm{v}} \, \frac{V - V_0}{V_0}, \tag{6}$$

giving a force, normal to the boundary, on the differential area element $\mathrm{d}A = h_{\mathrm{cell}} \, \Delta L$ between two vertices:

$$F_{\mathrm{v}} = C_{\mathrm{v}} \, \frac{V - V_0}{V_0} \, h_{\mathrm{cell}} \, \Delta L. \tag{7}$$

#### 5.4 Binding force

Once a cell vertex and a target vertex fall within the capture radius $r_{\mathrm{capture}}$ of one another (identified using a combined node-to-node and node-to-edge search, to avoid missing bindings when a vertex from one object would otherwise pass between two vertices of the other), they are bound with a force directly proportional to their separation,

$$F_{\mathrm{b}} = C_{\mathrm{b}} \, \Delta s, \qquad \Delta s = \sqrt{(x_1 - x_2)^2 + (y_1 - y_2)^2}, \tag{8}$$

where $C_{\mathrm{b}}$ is a chemical binding constant. This linear, Hookean-like form is a first approximation to the true receptor–ligand force–extension relationship, chosen for its simplicity and adequacy at the small displacements relevant once binding has occurred.

##### 5.5 Effective viscous force

All vertices move under low-Reynolds-number ($\mathrm{Re} \sim 10^{-3}$–$10^{-6}$) dynamics, so inertial terms are neglected and each vertex moves at the velocity that instantaneously balances the net elastic force against drag. A direct Stokes-drag treatment ($F_{\mathrm{d}} = 6\pi\eta_{\mathrm{f}} R v$, with $R$ set by shape-matching to the local edge geometry) makes vertex velocity depend explicitly on the edge length $\Delta L$, violating the mesh-independence required of the model; we therefore instead combine the viscous drag of the surrounding fluid with the intrinsic viscoelasticity of the membrane itself (represented as a Maxwell element in series with each edge's elastic response) into a single effective viscous force,

$$F_{\mathrm{eff}} = \alpha \, h_{\mathrm{cell}} \, \Delta L \, v, \tag{9}$$

with the combined proportionality constant $\alpha$ fitted to experimental data (Materials and Methods) rather than derived from first principles. Under this force law, the velocity produced by any single force in Table S1 of the main text force list is independent of $\Delta L$, confirming mesh-independence of the resulting vertex velocities.

##### 5.6 Thermal fluctuations

To represent stochastic thermal motion of the membrane, each vertex's overdamped equation of motion $\dot{x}(t) = f(x(t))$ is supplemented with a noise term $\eta(t)$ satisfying $\langle \eta(t)\eta(t') \rangle = 2D\,\delta(t - t')$, integrated with the explicit Euler–Maruyama scheme

$$x(t + \Delta t) = x(t) + \Delta t \, f(x(t)) + \sqrt{\Delta t}\,\mathcal{N}(t), \tag{10}$$

where $\mathcal{N}(t)$ is a zero-mean Gaussian random variable with variance $2D$, independent across time steps.

### 6 Actin reaction–diffusion network

This section expands on the biological motivation and derivation of the activator–inhibitor system summarised in the Model development section of the main text (Eqs. 1–3).

The activator field $A$ coarse-grains the signalling pathways that promote actin nucleation and polymerisation during Fc$\gamma$-receptor-mediated phagocytosis – principally the Arp2/3 complex and Rho-family GTPases such as Cdc42, together with the nucleation-promoting factors (WASP, WAVE) that couple them to Arp2/3. The inhibitor field $B$ coarse-grains the opposing suppressive machinery: GAP proteins that inactivate Rho GTPases, phosphatases such as PTEN that reduce $\mathrm{PIP}_3$ levels, and depolymerising/disassembly factors such as cofilin and coronin. Representing each side of this balance with a single effective species is a deliberate simplification, made necessary by the impracticality of measuring or separately modelling every regulatory component during phagocytosis, and mirrors similar coarse-grainings used in reaction–diffusion models of chemotaxis [4].

The governing equations (main text Eqs. 1–2) are

$$\dot{A} = D_A \nabla^2 A - \tfrac{1}{\tau_A} A + H(x)\, \gamma\, \tfrac{A}{B}, \tag{11}$$

$$\dot{B} = D_B \nabla^2 B - \tfrac{1}{\tau_B} B + H(x)\, \beta\, A, \tag{12}$$

where $H(x)$ is a step function restricting synthesis of both species to the region of membrane currently bound to the target, approximated numerically as acting over a thin surface layer of depth equal to the lattice spacing $\Delta x$ (chosen so the numerical solution is insensitive to the precise value of $\Delta x$). Unlike classical Turing-type activator–inhibitor systems, which typically combine local activation with *global* inhibition, both species here diffuse and act only *locally*: this choice reflects the fact that the biological inhibitors above (GAPs, phosphatases, depolymerising factors) act at short range in the plasma membrane, not as a diffuse global field, and was found to be the simplest, most numerically stable reaction–diffusion structure capable of reproducing the localised, self-limiting pseudopod growth observed experimentally; more elaborate alternatives (nonlinear activation, explicit saturation terms, three or more interacting species) were explored but offered no qualitative improvement.

The resulting actin-driven protrusive force at each vertex is

$$F_{\mathrm{a}} = C_{\mathrm{a}}\, (A - \zeta B)\, h_{\mathrm{cell}}\, \Delta L, \tag{13}$$

where $\zeta$ is a coefficient of proportionality for the inhibitor's share of the force (denoted by the Old English letter thorn in the original thesis derivation; we use $\zeta$ here to avoid a font-encoding dependency). $\zeta$ is fixed at unity in the twelve-parameter calibration used throughout the main text, giving the $F_{\mathrm{a}} = C_{\mathrm{a}}(A - B)h_{\mathrm{cell}}\Delta L$ of main-text Eq. 3, but is retained here as a separate symbol for generality. As for the other forces, this construction makes the actin-driven component of vertex velocity independent of the lattice spacing $\Delta x$.

### 7 Fixed in-plane lattice for actin

The activator–inhibitor system is solved on a fixed, regular Eulerian lattice of spacing $\Delta x$ underlying the moving vertex boundary, rather than on the deforming vertex mesh itself, so that the reaction–diffusion PDEs can be discretised and solved by finite differences at every time step. Each vertex maps to a single lattice site (Fig. S6a); the discrete boundary between vertices is then filled in using Bresenham's line algorithm [5], and a flood-fill algorithm identifies which lattice sites lie in the cell interior, correcting for the small gaps Bresenham's algorithm can leave in the traced boundary.

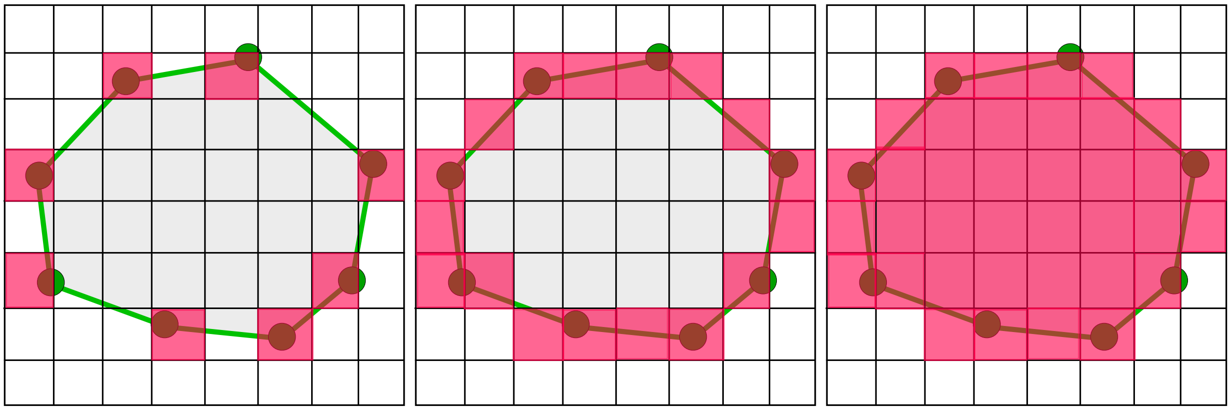

Figure S6: **Construction of the fixed in-plane lattice.** **a,** Each vertex of the moving boundary is mapped to a single Eulerian lattice site. **b,** Bresenham's line algorithm fills in the lattice sites connecting adjacent mapped vertices, tracing the cell boundary. **c,** A flood-fill algorithm identifies lattice sites in the cell interior, distinguishing them from sites outside the solution domain.

Interior lattice sites are initialised at $A_0 \approx 10^5$ molecules per $\mu m^2$, converted from a literature estimate of $\sim 100\,\mu M$ actin density in living cells [6]; all other sites start at zero concentration. A no-flux boundary condition is imposed at the membrane, consistent with the plasma membrane acting as an impermeable barrier to actin and its regulators.

As the cell boundary moves, lattice sites are added to and removed from the solution domain at every time step. Each site is classified into one of three cases: (i) a site that remains inside the cell retains its previous concentration as the initial value for the new time step; (ii) a site that is removed (moves from inside to outside the domain) has its concentration redistributed among its non-zero neighbouring sites within a cut-off radius $r_{\text{cutoff}} = \Delta x$ (the eight-site Moore neighbourhood); (iii) a site newly added to the domain is initialised to the average concentration of its non-zero neighbours within the same cut-off radius. Diffusion rapidly smooths the resulting small perturbations, so this bookkeeping does not introduce numerical instability into the reaction–diffusion solution.

Figure S7 illustrates this reconfiguration explicitly for a single vertex displacement: as the vertex moves, the lattice site(s) it vacates are removed and redistributed to non-zero neighbours within $r_{\text{cutoff}}$, while the site(s) it newly occupies are added and initialised from the average of their non-zero neighbours, keeping the lattice representation of the cell interior synchronised with the moving vertex boundary at every time step.

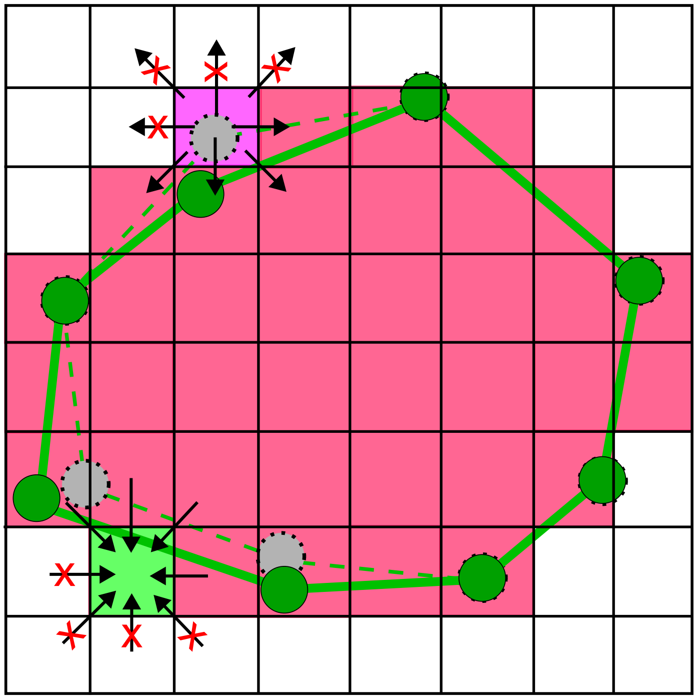


Figure S7: **Adding and removing lattice sites as the vertex boundary moves, based on the Moore neighbourhood.** As a vertex moves, lattice sites within its cut-off radius $r_{\text{cutoff}} = \Delta x$ (shaded) are added to or removed from the solution domain; a removed site's concentration is redistributed among its non-zero neighbours, and a newly added site is initialised to the average of its non-zero neighbours. Empty (zero-concentration) boxes are ignored in both operations.

### 8 Parameter fitting: optimisation diagnostics

This section illustrates the gradient-descent/Adam optimisation of the twelve-parameter, cell-type-specific neutrophil fit referred to in the Model Results section of the main text and in Section 9 below. $\dot{\theta}$ was excluded from the loss during this fit (Eq. 4 reduces to a five-term, fifteen-denominator objective): its experimental radius-trend is non-monotonic in bead radius, whereas every one of the twelve model parameters moves $\dot{\theta}$ monotonically with radius (confirmed by an exhaustive one-parameter-at-a-time sweep of all twelve parameters at all three bead radii), so no achievable parameter set can fit it, and retaining it in the objective measurably degraded the fit of the other five, better-behaved terms. $\dot{\theta}$ continues to be simulated and is shown, unfitted, in main-text Fig. 3d.

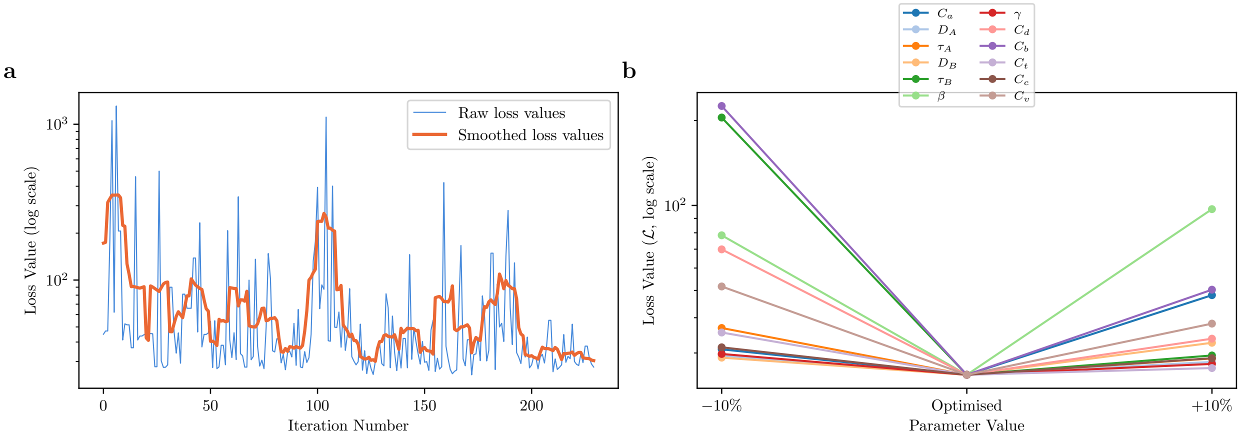



Figure S8: **Convergence and sensitivity of the twelve-parameter neutrophil fit. a,** Loss value (log scale) against gradient-descent iteration, concatenated across all optimisation phases (Adam optimiser, $\hat{\alpha} = 0.015$, $\beta_1 = 0.9$, $\beta_2 = 0.999$, $\epsilon = 10^{-8}$; step size reduced partway through from an initial $\hat{\alpha} = 0.05$ to damp loss volatility). Loss falls from 44.9 to a converged value of 24.6 (a $\sim$45% reduction) over the full optimisation history; the run was concluded once the loss plateaued for 50+ consecutive iterations with no further improvement. **b,** Sensitivity check at the converged parameter set (log scale): each of the twelve parameters is independently perturbed by $\pm 10\%$ with all others held at their optimum, replicating the verification approach of [1]. The loss increases in both directions for every parameter, confirming convergence to a local minimum rather than an edge of the search.

A residual reproducibility issue was found and fixed during this fit: seven distinct numerical bugs in the C++ vertex-model implementation (chiefly Heron's-formula triangle-area and circumcenter calculations in the curvature-force geometry evaluating to a floating-point NaN, rather than the intended $\sim 0$, for near-collinear vertex configurations, plus a heap-use-after-free in the model's destructor and an integer division-by-zero in the logging routine), identified by bisecting a rare simulation instability with UndefinedBehaviorSanitizer and AddressSanitizer. All three bead radii were re-verified error-free under AddressSanitizer after the fix; the resulting loss at the converged parameter set (25.1) is consistent with the value recorded during optimisation (24.6), confirming the instability was an intermittent edge case rather than a systematic error in the reported fit.

A separate pass, made while investigating a non-monotonic artefact in the cell-radius sweep (main-text Fig. 6b), found four further defects. Three are purely numerical, found while confirming convergence of the elliptical-target (mt4–mt6) sweep against a half-timestep ($\Delta t = 5 \times 10^{-4}$s) run: the remeshing cadence was tied to the raw integration-step count rather than physical time, so it silently drifted out of step with $\Delta t$ under any timestep other than the one it was tuned against; a vertex's cross-object `.bound` pointer was left dangling, at six call sites, after its binding partner was deleted during remeshing; and an object's ring head-of-list pointer was left dangling after remeshing deleted the vertex it referenced. Two mt4/mt5/mt6 points reproducibly diverge even with these fixed and remain excluded from the reported sweep pending further characterisation. Fourth, and the direct cause of the cell-radius artefact: the two binding routines (`bind_other_vertices`, `bind_other_edges`) each resolved binding decisions for the full vertex ring in two sequential passes, one direction fully before the other; because binding is first-come-first-served, whichever direction was evaluated first held a systematic priority on every contested vertex, compounding over a run into a left/right binding-count imbalance exceeding 20% at some cell/target size ratios (confirmed directly by instrumenting the bound-vertex count on each side for a symmetric, noise-free approach) and, in particular, the dip in engulfment rate at $R_{\text{cell}} = 4.5\ \mu\text{m}$ in main-text Fig. 6b. Interleaving the two passes (alternating direction one vertex at a time, rather than completing one direction before starting the other) resolved this: the same instrumentation shows left/right imbalance of at most a few percent across the cell-radius range once fixed. Correcting this symmetry bias changed the simulated trajectory enough that $R_{\text{cell}} = 4.5\ \mu\text{m}$, and several other points across the reported sweeps, began reaching a separate, rare, pre-existing linked-list corruption in the remeshing routine that the previous, biased trajectory never reached. Investigating this surfaced two further, independent defects, both now fixed. First, whenever a mesh gap grew enough in a single timestep to need more than one new vertex (an infrequent event – most remeshing calls need at most one), the insertion loop placed each new vertex immediately adjacent to the fixed starting vertex rather than after the previously-inserted one, so multi-vertex insertions came out in reversed geometric order, folding that stretch of the boundary back on itself; fixed by inserting after a pointer that walks forward with each new vertex instead of a fixed anchor. Second, a near-singular term in the curvature force (which scales as $1/R$ for local radius of curvature $R$) could occasionally give a single vertex a very large one-timestep displacement, which the fold above then had no way to recover from; fixed with a defensive per-timestep displacement cap (five mesh edge-lengths) that only ever engages for this rare case, confirmed not to alter the reported trajectories otherwise. Together these resolved the corruption for every previously-affected point checked directly, including $R_{\text{cell}} = 4.5\ \mu\text{m}$ (main-text Fig. 6b) and the two mt4/mt5/mt6 points noted above.

A third, rarer defect was found while verifying the above against the full parameter range: a stale cross-object `.bound` reference (confirmed with AddressSanitizer as a heap-use-after-free) that can arise when one object's remeshing call creates a new bound vertex pair and the other object's remeshing call, moments later in the same timestep, ends up holding a second, inconsistent reference to one of them. Every vertex-deletion and -creation site already responsible for maintaining this cross-object pointer was audited and confirmed individually correct, so the inconsistency likely originates from address reuse following an as-yet-unlocated deletion elsewhere; it was not resolved by the timestep-cadence and dangling-pointer fixes described above. Silently clearing the stale reference and continuing was tried and rejected: it stopped the crash but let the affected run terminate a full timestep early with visibly wrong summary statistics (order-of-magnitude too high circumference and a sign-reversed approach velocity) rather than failing. A defensive check was added instead that verifies the pointer is mutually consistent (each vertex's partner points back to it) before every use, and terminates the run cleanly if not, so the completion-audit pipeline excludes it exactly as for the other rare defects here rather than reporting silently biased data. This defect is deterministic for the $R = 2.3\ \mu\text{m}$ bead radius specifically (one of the three radii fitted against experiment; main-text Fig. 3 therefore retains its pre-this-revision simulated trace for that radius) and contributes some of the exclusions in the cell/target-radius grid (main-text Fig. 6c), disproportionately at smaller target radii; it does not affect $R_{\text{cell}} = 4.5\ \mu\text{m}$ or either mt4/mt5/mt6 point. Across all reported parameter sweeps, regenerated from the corrected binary, 113 of 123 points (92%) now complete cleanly; the remainder are flagged and excluded by the same completion-audit mechanism rather than included with compromised data.

#### 8.1 Single-parameter macrophage fit

This section gives the full sweep underlying main-text Fig. 4, referred to in the main text's “Macrophage fit via a single mechanical parameter” subsection, together with diagnostic detail on the $R = 2.5\ \mu\text{m}$ instability. All runs here use $R_{\text{cell}} = 8.1\ \mu\text{m}$ (the measured macrophage value) and the eleven non-$C_{\text{t}}$ parameters fixed at their converged neutrophil values (Section 9); only $C_{\text{t}}$ is varied, and the loss is the same five-term, $\dot{\theta}$-excluded objective used for the neutrophil fit, pooled jointly over $R = 6.3$ and $10.7\ \mu\text{m}$ (ten terms total, five per radius) rather than scored at either radius alone – fitting to one radius in isolation was found to overfit it at real cost to the other (below).

Table S2: **Cortical-tension sweep at $R_{\text{cell}} = 8.1\ \mu$m, jointly over $R = 6.3$ and $10.7\ \mu$m.** $C_{\text{t}} = 0.038594\ldots$ is the unmodified, converged neutrophil value; all other rows change only $C_{\text{t}}$. “Pooled” is the joint five-term-per-radius loss actually minimised; the two per-radius columns are shown for comparison and are each the same five-term loss evaluated at that radius alone.

| $C_{\text{t}}$ | Pooled loss | $R = 6.3\ \mu\text{m}$ loss | $R = 10.7\ \mu\text{m}$ loss |
| --- | --- | --- | --- |
| 0.0386 (neutrophil) | 24.76 | 14.31 | 31.95 |
| 0.045 | 24.21 | 12.33 | 31.94 |
| 0.05 | 20.75 | 12.41 | 26.59 |
| 0.055 | 18.96 | 12.43 | 23.76 |
| 0.06 (old $R = 6.3$-only pick) | 19.06 | 9.98 | 25.04 |
| **0.065** | **14.54** | **12.09** | **16.64** |
| 0.07 | 15.52 | 12.73 | 17.87 |
| **0.08** | **14.55** | 12.87 | 16.05 |
| 0.10 | 18.10 | 16.84 | 19.28 |
| 0.15 | 23.21 | 23.76 | 22.65 |
| 0.20 | 28.32 | 28.76 | 27.87 |
| 0.30 | – | – | did not converge |
| 0.50 | – | – | did not converge |

The minimum at $C_{\text{t}} = 0.06$ reported for the earlier, $R = 6.3\ \mu\text{m}$-only version of this fit is a comparatively poor joint fit once $R = 10.7\ \mu\text{m}$ is scored alongside it (pooled loss 19.1, versus 9.98 at $R = 6.3\ \mu\text{m}$ alone): the pooled loss instead bottoms out on a broad, near-flat plateau spanning $C_{\text{t}} \approx 0.065$–$0.08$ (pooled loss 14.5 at both ends of this range, not resolvably different), well clear of $C_{\text{t}} = 0.06$ on one side and of the rise toward $C_{\text{t}} = 0.1$ on the other. We take $C_{\text{t}} = 0.065$, the lower and first-found edge of this plateau, as the representative value used in the main text. At $C_{\text{t}} = 0.3$ and 0.5, $R = 6.3\ \mu\text{m}$ still converges but $R = 10.7\ \mu\text{m}$ fails within a generous 2400 s timeout (two attempts each), so no pooled loss is defined at these two rows (the successful $R = 6.3\ \mu\text{m}$ run's individual loss was not separately retained, since the pooling script only records a row once both radii complete) – consistent with the frustrated-phagocytosis threshold behaviour identified for a single generic target in main-text Fig. 6e once cortical tension is high and the target approaches the cell's own size, not a numerical failure specific to this sweep.

### 9 Model parameters

The main text (Model development section) describes the current fitting methodology: twelve parameters – $C_a$, $D_A$, $\tau_A$, $D_B$, $\tau_B$, $\beta$, $\gamma$, $C_d$, $C_b$, $C_t$, $C_c$ and $C_v$ – fitted independently for each phagocyte type against a loss function (Eq. 4; a five-term, $\dot{\theta}$-excluded objective for the neutrophil fit reported here, see Section 8). This supersedes an earlier calibration, reported previously [1], in which only nine parameters were fitted (with $C_t$, $C_c$ and $C_v$ instead fixed at literature values) against a single pooled fit rather than separate neutrophil and macrophage fits. The twelve-parameter, cell-type-specific neutrophil fit has since converged (loss = 25.1, Section 8); the corresponding independent, twelve-parameter macrophage refitting remains in progress. In its place we report, as a narrower interim result, a single-parameter macrophage fit (the main text’s “Macrophage fit via a single mechanical parameter” subsection; Section 8.1) in which only cortical tension $C_{\mathrm{t}}$ is adjusted away from the neutrophil fit, to 0.065, fitted jointly against $R = 6.3$ and $10.7\ \mu$m at the measured macrophage cell radius $R_{\mathrm{cell}} = 8.1\ \mu$m; this single-parameter value is not adopted as a converged macrophage parameter set and is not included in Table S3 below. Table S3 therefore reports the fixed numerical/geometric parameters (unaffected by either fit), the converged twelve-parameter neutrophil values, and, for context, the previously reported nine-parameter pooled fit; the macrophage seed values used to initialise its (still in-progress) twelve-parameter optimisation are as previously given for the neutrophil seed and are omitted here for brevity.

Table S3: Fixed geometric/numerical parameters, and parameter values from model development. Starred values are fitted (nine-parameter, pooled fit, reported previously [1]); daggered values are the converged twelve-parameter, neutrophil-specific fit (loss = 25.1, Section 8); unmarked values were fixed from independent measurement or numerical convergence requirements throughout.

| Parameter | Symbol | Value | Source |
| --- | --- | --- | --- |
| Time step | $\Delta t$ | $10^{-3}$ s | numerical convergence |
| Lattice spacing | $\Delta x$ | 0.1 $\mu$m | numerical convergence |
| Edge length | $\Delta L$ | 0.2 $\mu$m | numerical convergence |
| Curvature length scale | $\lambda$ | 0.5 $\mu$m | pseudopod width scale |
| Capture radius | $r_{\text{capture}}$ | 0.1 $\mu$m | = lattice spacing |
| Binding constant$^*$ | $C_b^*$ | $0.537\ \mu\text{N}\ \mu\text{m}^{-1}$ | nine-parameter fit |
| Viscosity constant$^*$ | $C_d^*$ | $65.1\ \mu\text{N s}\ \mu\text{m}^{-3}$ | nine-parameter fit |
| Actin force constant$^*$ | $C_a^*$ | $1.06 \times 10^{-5}\ \mu\text{N}\ \mu\text{m}^{-2}$ | nine-parameter fit |
| Activator diffusion constant$^*$ | $D_A^*$ | $0.0131\ \mu\text{m}^2\,\text{s}^{-1}$ | nine-parameter fit |
| Inhibitor diffusion constant$^*$ | $D_B^*$ | $0.0015\ \mu\text{m}^2\,\text{s}^{-1}$ | nine-parameter fit |
| Activator lifetime$^*$ | $\tau_A^*$ | 6.67 s | nine-parameter fit |
| Inhibitor lifetime$^*$ | $\tau_B^*$ | 7.69 s | nine-parameter fit |
| Activator production rate$^*$ | $\gamma^*$ | $1.12 \times 10^5\ \mu\text{m}^{-2}\,\text{s}^{-1}$ | nine-parameter fit |
| Inhibitor production rate$^*$ | $\beta^*$ | $0.062\ \text{s}^{-1}$ | nine-parameter fit |
| Actin force constant$^\dagger$ | $C_a$ | $1.03 \times 10^{-7}\ \mu\text{N}\ \mu\text{m}^{-2}$ | neutrophil fit |
| Activator diffusion constant$^\dagger$ | $D_A$ | $9.17 \times 10^{-4}\ \mu\text{m}^2\,\text{s}^{-1}$ | neutrophil fit |
| Activator lifetime$^\dagger$ | $\tau_A$ | 0.0249 s | neutrophil fit |
| Inhibitor diffusion constant$^\dagger$ | $D_B$ | $1.10 \times 10^{-3}\ \mu\text{m}^2\,\text{s}^{-1}$ | neutrophil fit |
| Inhibitor lifetime$^\dagger$ | $\tau_B$ | 1.014 s | neutrophil fit |
| Inhibitor production rate$^\dagger$ | $\beta$ | $0.310\ \text{s}^{-1}$ | neutrophil fit |
| Activator production rate$^\dagger$ | $\gamma$ | $9.32 \times 10^6\ \mu\text{m}^{-2}\,\text{s}^{-1}$ | neutrophil fit |
| Viscosity constant$^\dagger$ | $C_d$ | $1.561\ \mu\text{N s}\ \mu\text{m}^{-3}$ | neutrophil fit |
| Binding constant$^\dagger$ | $C_b$ | $0.0483\ \mu\text{N}\ \mu\text{m}^{-1}$ | neutrophil fit |
| Tension force constant$^\dagger$ | $C_t$ | $0.0386\ \mu\text{N}\ \mu\text{m}^{-1}$ | neutrophil fit |
| Curvature force constant$^\dagger$ | $C_c$ | $1.04 \times 10^{-5}\ \mu\text{N}\ \mu\text{m}^{-1}$ | neutrophil fit |
| Volume force constant$^\dagger$ | $C_v$ | $10.55\ \mu\text{N}\ \mu\text{m}^{-2}$ | neutrophil fit |
